# Phylogeny and Diversification of Cranes (Gruiformes: Gruidae) Based on Whole Genome Markers

**DOI:** 10.64898/2026.12.16.773036

**Authors:** P. Conrad Williams, Carey Krajewski, Kamal M. Ibrahim

## Abstract

Cranes (Gruidae) are a globally distributed family of large birds associated primarily with wetlands and open habitats. Although relationships within Gruidae have been studied using mitochondrial genomes, the placement of several major lineages within Gruinae has remained difficult to resolve. Here, we use ultraconserved element (UCE) data from all 15 extant crane species and two outgroups to estimate a nuclear phylogeny, infer divergence times, and reconstruct the broad biogeographic history of cranes. Most analyses recovered a strongly supported topology that agreed with the mitochondrial phylogeny in recovering the “Pacific Rim” clade (the Brolga, Sandhill, White-naped, and Sarus Cranes) but differed in the placement of the Anthropoides species group (the Blue, Demoiselle, and Wattled Cranes). In our nuclear topology, the Anthropoides species group was sister to the Pacific Rim clade rather than to the Americana species group. Concordance analyses indicate substantial gene-tree discordance along the gruine backbone, consistent with rapid early diversification and incomplete lineage sorting. Divergence-time estimation the split between Balearicinae and Gruinae near 21 Ma, and the radiation of extant gruine species groups between approximately 6.5 and 9 Ma. Ancestral range reconstruction supported an Asian origin for most gruines followed by repeated intercontinental dispersal, including colonization of North America and Australia. Considering these results, we recommend reviving the genera *Anthropoides* and *Bugeranus*. These results provide a nuclear phylogenomic framework for crane evolution and clarify the timing, geographic context, and taxonomic implications of crane diversification.

**Lay Summary:** Cranes are found across much of the world, usually in wetlands and open habitats. Although the 15 living crane species are well known, their deeper evolutionary relationships have been difficult to resolve. Earlier work used mitochondrial genomes and recovered several major groups, including the “Pacific Rim” group containing the Brolga, Sandhill, White-naped, and Sarus Cranes. However, mitochondrial DNA represents only one inherited genetic history and may not match the true species history when lineages split rapidly. In this study, we used nuclear genomic data from all living crane species and two close relatives to reconstruct crane evolution. Our results supported the Pacific Rim clade but placed the Anthropoides group (the Demoiselle, Blue, and Wattled Cranes) differently than the earlier mitochondrial work. We estimated that the main radiation of modern gruine cranes occurring about 6.5–9 million years ago, probably in Asia during a period of climatic and habitat change.

## INTRODUCTION

Crane (Gruidae) consists of 15 extant species of large, long-legged birds with a nearly worldwide distribution (Johnsgard 1983). They are associated primarily with wetlands and open habitats, and many species migrate long distances between seasonal ranges. The family is typically divided into Balearicinae, containing the two African crowned cranes, and Gruinae, containing all other extant cranes. Although species boundaries within Gruidae are not highly contentious, relationships among crane species within Gruinae have long been controversial.

The most recent molecular estimate of the phylogeny of cranes was based on complete mitochondrial genomes (Krajewski et al. 2010). That analysis resolved many relationships with high support including a novel “Pacific Rim” clade consisting of the Sandhill Crane, White-naped Crane, Sarus Crane, and Brolga. Some recent taxonomic assessments have revived Antigone as a name for this “Pacific Rim” clade (Clements et al. 2025; Gill et al. 2025; The Howard & Moore Complete Checklist of the Birds of the World 2026). However, the mitochondrial genome is inherited as a single locus, and, thus, only provides a single locus perspective on the phylogeny of cranes. Rapid diversification near the base of Gruinae could lead to incomplete lineage sorting making the most contentious relationships among cranes difficult to confidently resolve with a single locus (Krajewski 2019). A nuclear phylogenomic dataset is therefore needed to test whether the mitochondrial topology reflects true speciation history of crane.

Ultraconserved elements (UCEs) are genomic regions that are highly conserved across deeply divergent taxa (Bejerano et al. 2004). Sequence-capture probes that target UCE cores also recover flanking sequence that varies among closely related taxa, allowing UCE datasets to be applied across multiple evolutionary timescales (McCormack et al. 2012; Faircloth et al. 2012; Smith et al. 2014; White and Braun 2019). UCEs are well suited for reconstructing relationships across Gruidae because they can be recovered from archival DNA. Furthermore, UCEs have proven useful in resolving difficult phylogenetic problems including those where mitochondrial sequences or morphological data have failed to resolve recalcitrant nodes (Crawford et al. 2012; Salter et al. 2020; Kirchman et al. 2021; Hruska et al. 2023)

Here, we use UCE data from all 15 extant crane species and two outgroups to infer a nuclear phylogeny for Gruidae, comparing results across concatenated maximum likelihood, Bayesian, SVDQuartets, and ASTRAL analyses. We also test alternative phylogenetic hypotheses, estimate gene and site concordance, infer divergence times using fossil-calibrated Bayesian analyses, and reconstruct continental-scale historical biogeography with BioGeoBEARS. This analysis provides the most robust estimate of crane phylogeny to date and estimates of the timing and geographic context of crane diversification. Throughout this manuscript, we use names consistent with the BirdLife International Checklist of the Birds of the World v10 and Krajewski et al. 2010. In table 1, we’ve provided a reference for the taxonomy of each sample used in the study including informal species groups that have consistently been recovered in previous phylogenetic studies (HBW and BirdLife International 2026).

**Table 1:** Relevant taxonomy for the samples used in this study including informal species groups established by Krejewski 1989. Specie names and authorship are consistent with the BirdLife International Checklist of the Birds of the World v10 (HBW and BirdLife International 2026).

| Order Gruiformes |
|---|
| Family Psophiidae (Bonaparte 1831) |
| Genus *Psophia* (Linnaeus 1758) |
| *P. crepitans* (Linnaeus 1758) – Grey-winged Trumpeter |
| Family Aramidae |
| Genus *Aramus* (Vieillot 1816) |
| *A. guarana* (Linnaeus 1766) – Limpkin |
| Family Gruidae (Vigors 1825) |
| Sub-family Balearicinae (Brasil 1913) |
| Genus *Balearica* (Brisson 1760) |
| *B. pavonina* (Linnaeus 1758) – Black Crowned Crane |
| *B. regulorum* (Bennett 1834) – Grey Crowned Crane |
| Sub-family Gruinae (Vigors 1825) |
| Genus *Leucogeranus* (Bonaparte 1855) |
| *L. leucogeranus* (Pallas 1773) – Siberian Crane |
| [Species Group Anthropoides (Krajewski 1989)] |
| Genus *Anthropoides* (Vieillot 1816) |
| *A. paradisea* (Lichtenstein 1793) – Blue Crane |
| *A. virgo* (Lineaus 1758) – Demoiselle Crane |
| Genus *Bugeranus* (Gloger 1842) |
| *B. carunculatus* (Gmelin 1789) – Wattled Crane |
| Genus *Grus* (Brisson 1760) |
| [Species Group Canadensis (Krajewski 1989)] |
| *G. canadensis* (Linneaus 1758) – Sandhill Crane |
| *G. c. canadensis* (Linneaus 1758) |
| *G. c. pratensis* (Meyer 1794) |
| [Species Group Antigone (Krajewski 1989)] |
| *G. vipio* (Pallas 1811) – White-naped Crane |
| *G. rubicunda* (Perry 1810) – Brolga |
| *G. antigone* (Linneaus 1758) – Sarus Crane |
| *G. a. Antigone* (Linnaeus, 1758) |
| *G. a. gillae* (Schodde, Blackman, and Haffenden 1989) |
| [Species Group Americana (Krajewski 1989)] |
| *G. japonensis* (Müller 1776) – Red-crowned Crane |
| *G. americana* (Linneaus 1758) – Whooping Crane |
| *G. grus* (Linneaus 1758) – Eurasian Crane |
| *G. monacha* (Temminck 1835) – Hooded Crane |
| *G. nigricollis* (Przevalski 1876) – Black-necked Crane |

## METHODS

### Taxon sampling and data acquisition

We used high-quality archival DNA extracts for all 15 crane species and two outgroups (Supplemental Table S1). We included samples from two geographically isolated subspecies for both Sandhill Crane (*Grus canadensis canadensis and G. c. pratensis*) and Sarus Crane (*Grus antigone antigone* and *G. a. gillae*). We used the Limpkin (*Aramus guarauna*) and Grey-winged Trumpeter (*Psophia crepitans*) as outgroups. These taxa represent the closest living relatives of cranes (Stiller et al. 2024). All DNA extracts were originally obtained from whole-blood samples using a phenol-chloroform extraction protocol (Krajewski 1989; Krajewski and Fetzner Jr 1994). Library preparation, enrichment for UCE loci, and sequencing of 150-bp paired-end reads were performed by Arbor Biosciences (Ann Arbor, Michigan, USA) using the myBaits targeted sequencing service. Enrichment used the Tetrapod 5k version 1 probe set, which targets 5,060 UCE loci (McCormack et al. 2012).

### Assembly, alignment, and filtering

Reads were assessed initially using FastQC (Andrews 2010). Quality filtering, assembly, and alignment were performed with PHYLUCE 1.6.8 (Faircloth 2016). Reads were first filtered for quality and length using Illumiprocessor 2.0.9 (Faircloth 2013), a wrapper for Trimmomatic (Bolger et al. 2014), under the default PHYLUCE settings. Assemblies were generated with ABySS using a k-mer size of 63 after empirical testing of alternative k values, with highest N50 used as the selection criterion (Simpson et al. 2009). UCE probe sequences were matched to contigs using LASTZ as implemented in PHYLUCE (Harris 2007). Contigs that did not match a UCE probe sequence, matched more than one UCE probe sequence, or were associated with probes matching multiple contigs within an assembly were discarded. Loci recovered in fewer than three taxa were also removed. Remaining loci were aligned with MAFFT (Katoh and Standley 2013).

We created four alignment datasets to assess the effects of taxon completeness and trimming strategy (Table 2). First, two datasets were generated using different trimming approaches: one employing PHYLUCE’s default edge-trimming method (the “defaultTrim” datasets) and the other using Gblocks, which removes ambiguously aligned characters from each alignment (Talavera and Castresana 2007). Each of these datasets was then filtered according to taxon completeness, resulting in two additional versions: one requiring complete taxon representation in every alignment (the “100p” datasets) and another requiring a minimum of 75% taxon representation per alignment (the “75p” datasets).

**Table 2:**
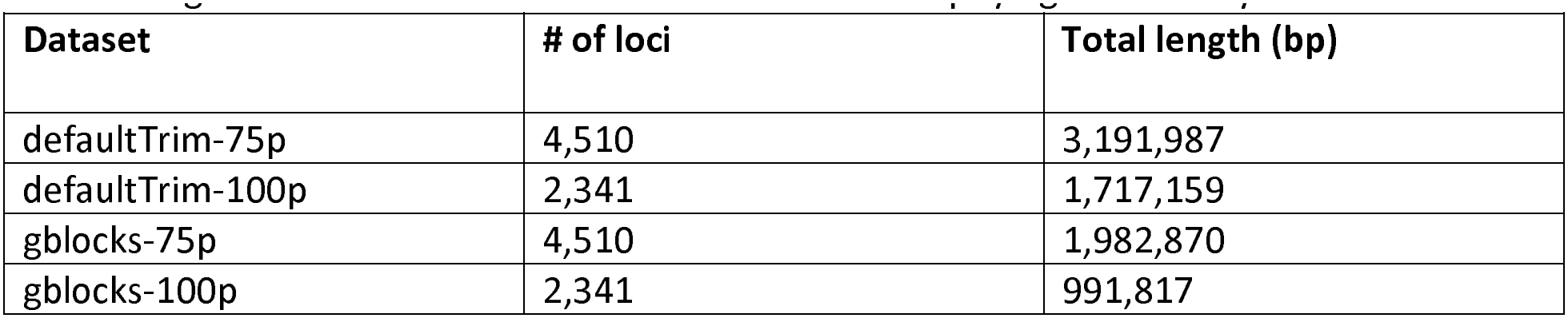
Alignment sizes for the four UCE datasets used in phylogenetic analyses.

### Partitioning, model selection, and maximum likelihood inference

We evaluated several partitioning strategies for each dataset. First, we analyzed alignments partitioned by UCE locus. Second, we analyzed each concatenated dataset without partitioning. For both approaches, we used ModelFinder to select the best-fitting model for each partition or alignment using the Bayesian information criterion (Kalyaanamoorthy et al. 2017). Third, we used Sliding-Window Site Characteristics using Entropy (SWSC-EN) to divide each UCE locus into three regions representing the variable left flank, conserved core, and variable right flank (Tagliacollo and Lanfear 2018). For SWSC-EN partitions, we used ModelFinder with TESTMERGE and the -rcluster 10 heuristic to limit model search to GTR and its submodels and merge putative partitions evolving under similar models. Maximum likelihood phylogenies were inferred with IQ-TREE 2.0.3 (Minh et al. 2020).

### Bayesian inference and hypothesis testing

We performed Bayesian tree inference with MrBayes for each of the four alignment datasets (Ronquist and Huelsenbeck 2003). For these analyses, we reran ModelFinder on the SWSC-EN partitioning schemes using TESTMERGE and -rcluster 10 while limiting the model set to models available in MrBayes. For each dataset, we ran two independent analyses of four chains each, sampling trees every 1,000 generations for 20 million generations and discarding the first 25% as burn-in. After evaluating convergence in Tracer v1.7.2 (Rambaut et al. 2018), we extended the 75% completeness datasets to 50 million generations. We assessed convergence using the potential scale reduction factor for model parameters and visual inspection of traces in Tracer.

We performed Shimodaira-Hasegawa (SH) and Approximately Unbiased (AU) tests in IQ-TREE for all four alignments under locus-based partitions and their best-fitting models (Shimodaira and Hasegawa 1999; Shimodaira 2002). Candidate trees were generated in PAUP* by enumerating all 945 fully bifurcating topologies consistent with the framework phylogeny used by Krajewski et al. (2010). We summarized the SH and AU confidence sets using strict consensus trees.

### Species tree analyses and concordance factors

We used ASTRAL 5.7.1 and SVDQuartets as additional species tree approaches. For ASTRAL analyses, we first inferred gene trees for each UCE alignment with IQ-TREE. Because low-information UCE loci can produce poorly estimated gene trees, we repeated ASTRAL analyses after filtering loci to the top 50% and top 25% ranked by counts of parsimony-informative sites. We also summarized gene trees after collapsing branches with less than 10% and less than 50% bootstrap support. For SVDQuartets, we used the implementation in PAUP* under default settings to estimate species trees directly from site-pattern frequencies (Chifman and Kubatko 2015; Chou et al. 2015).

To assess genomic support and discordance, we calculated gene concordance factors and site concordance factors using IQ-TREE (Minh et al. 2020; Mo et al. 2023; Lanfear and Hahn 2024). Gene concordance factors represent the proportion of UCE gene trees concordant with a focal branch of the primary topology. Site concordance factors represent the proportion of decisive sites concordant with each focal branch. For site concordance, we used IQ-TREE’s likelihood-based --scfl option that is more robust to homoplasy than the previous, parsimony-based implementation (Mo et al. 2023).

### Fossil calibrations and divergence time estimation

The fossil record of cranes as of 2010 was summarized by Krajewski et al. (2010). However, some of our understanding of the relationships of purported fossil Gruids to extant taxa has changed since then. Some discussion of the controversial taxonomy of crane fossils is provided along with Mayr’s more recent description of a late Miocene crane from southern Germany (Mayr et al. 2020). Considering the changing understanding of the crane fossil record and the discovery of new fossils, we chose a different approach to fossil calibration than Krajewski et al. We placed lognormal priors on two node ages: the divergence between Gruinae and Balearicinae and the divergence between Limpkin (*Aramus guarauna*) and Gruidae. Priors were generated using CladeDate in R (Claramunt 2022) from six fossils of cranes and crane relatives (Table S3, S4; Figure S29, S30).

We estimated divergence times in BEAST 2.7.6 (Bouckaert et al. 2019) using subsets of the gblocks-100 alignment. This dataset was selected because it had the highest taxonomic completeness and lowest alignment uncertainty, a potential source of branch-length error in divergence time analysis (Md Mukarram Hossain et al. 2015). We used SortaDate to select 200-, 500-, and 1,000-locus subsets ranked by bipartition support relative to the inferred topology, root-to-tip variance, and total tree length (Smith et al. 2018). To reduce partitioning complexity, we used ModelFinder to merge partitions while restricting the model set to those available in BEAST 2, retaining only the merged partitioning scheme. BEAST sampled substitution models using bModelTest (Bouckaert and Drummond 2017).

Topology search was disabled in BEAST, and divergence time analyses used the primary topology recovered by our previous phylogenetic analyses. For each 200-, 500-, and 1,000-locus dataset, we first ran a 200-million-generation test analysis, adjusted operator parameters based on those runs, and then ran final analyses for 1 billion generations. Convergence was assessed in Tracer v1.7.2, and divergence-time estimates were summarized in TreeAnnotator after removing the first 10% of samples as burn-in.

### Historical biogeography

We estimated ancestral ranges using BioGeoBEARS (Matzke 2013). To focus on broad intercontinental range evolution, species and subspecies were coded by breeding-range presence on continents. Most extant cranes were coded as present on a single continent, but *Grus grus* was coded as present in Europe and Asia, and *G. canadensis canadensis* was coded as present in North America and Asia.

We fit six BioGeoBEARS models: DEC, DIVALIKE, BAYAREALIKE, and versions of each including the founder-event speciation or jump parameter (j). DEC and DIVALIKE allow vicariance, whereas BAYAREALIKE assumes sympatric speciation. We selected among models using AICc and treated models within two AICc units as having equivalent support.

We incorporated relative distances among continental areas into the BioGeoBEARS models. Continental polygons were derived from country-level shapefiles downloaded with the geodata R package and assigned to continents using country code data (Hijmans et al. 2025). Russia was assigned to Asia, and Greenland was excluded to avoid shifting the North American centroid eastward. Continental polygons were aggregated and centroids calculated with terra (Hijmans 2025). We applied a 2,000-km buffer around the Asian centroid and 500-km buffers around other continental centroids, calculated pairwise distances among buffers, and converted these distances to relative values by dividing by the shortest distance and rounding to one decimal place. This provided a rough but suitable estimate of distances between contitents.

We also incorporated a dispersal-rate matrix to restrict dispersal to adjacent continents. Adjacent-continent dispersal rates were assigned a relative rate of 1, and nonadjacent-continent dispersal rates were assigned 10^-7 to approximate zero while avoiding computational problems. The matrix was symmetrical except for Asia-Australia dispersal. Asia-to-Australia dispersal was assigned a relative rate of 1, whereas Australia-to-Asia dispersal was assigned zero because repeated colonization of Australia by ancestors of the Brolga and the Australian Sarus Crane is more plausible than a single Australian origin followed by re-colonization of Asia, given genetic patterns in Sarus Cranes (Nevard et al. 2020). For every model, we ran BioGeoBEARS on 100 trees sampled from the second half of the BEAST run and report averages across those trees.

## RESULTS

Most tree inference methods recovered the same topology with high support, hereafter the primary topology (Figure 1; Table 3). This topology agrees with the mitochondrial genome phylogeny of Krajewski et al. (2010) in recovering the Pacific Rim clade but differs in the placement of the Anthropoides species group. In the nuclear topology, the Anthropoides species group, comprising *Anthropoides paradisea*, *A. virgo*, *and Bugeranus carunculatus*, is sister to the Pacific Rim clade rather than to the Americana species group. In the AU tests, all alternative topologies were rejected at alpha = 0.05 for the analyzed datasets. SH tests were more conservative, but strict consensus of the trees in the SH confidence set still recovered the Pacific Rim clade as sister to the Anthropoides species group (Figures S11-S14). The SH confidence sets most often failed to resolve relationships within the Americana species group and among *Leucogeranus leucogeranus*, the Americana species group, and the remaining gruine lineages.

**Figure 1:**
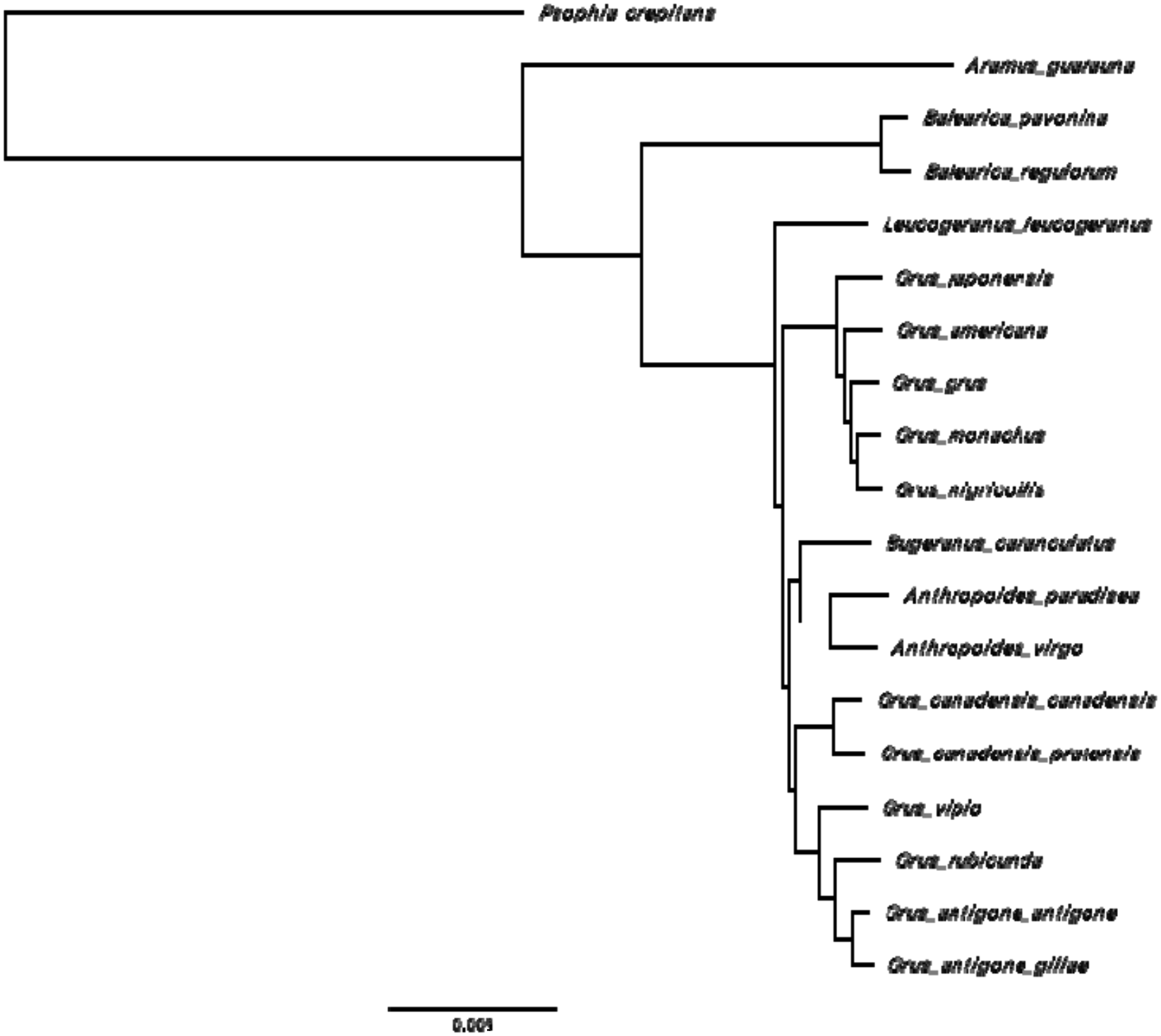
Maximum likelihood phylogenetic tree inferred from the gblocks-100 dataset using IQ-TREE. The partitioning scheme was created using SWSC-EN to divide UCEs into right, left, and core regions followed by ModelFinder partition merging. Branch lengths are proportional to substitutions per site. Ultrafast bootstrap and SH-like approximate likelihood ratio test values were 100 for all nodes.

**Table 3:**
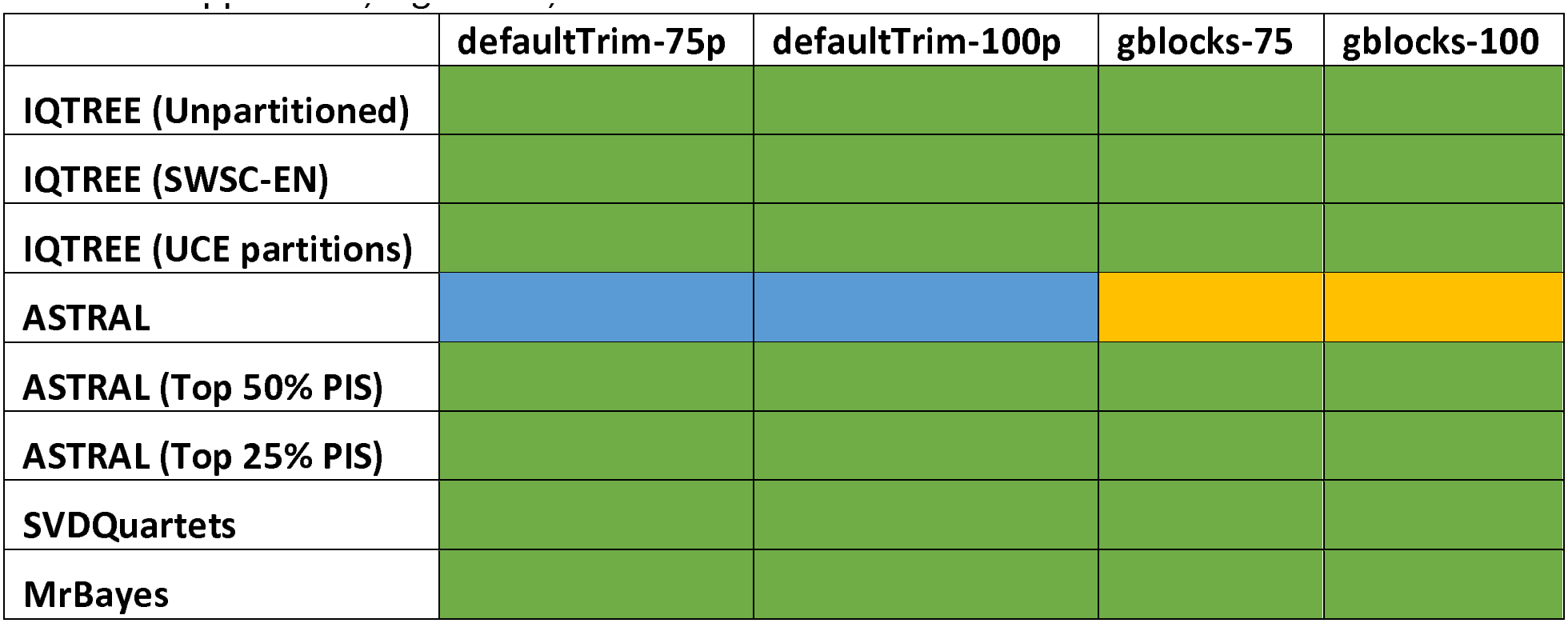
Table visualizing tree topologies recovered by different tree inference methods. The topology recovered by most analyses (green) is shown in Figure 3.1. The topologies recovered by ASTRAL prior to filtering loci by counts of parsimony informative sites (blue and orange) are shown in Appendix A, Figures S1, S2.

ASTRAL recovered two alternative topologies when run on unfiltered gene trees. For the defaultTrim datasets, ASTRAL recovered *G. a. gillae* as more closely related to *G. rubicunda* than to *G. a. antigone* and recovered *G. americana* as sister to *G. grus*. For the gblocks datasets, ASTRAL recovered the Anthropoides species group as sister to the Antigone species group, disrupting the Pacific Rim clade. However, ASTRAL recovered the primary topology after filtering gene trees to the top 50% or top 25% of loci ranked by parsimony-informative sites. Gene concordance factors were low, consistent with the sensitivity of unfiltered ASTRAL analyses to individual gene-tree error. Site concordance factors showed that the highest proportion of decisive sites for each internal branch was concordant with the primary topology (Figures 2-3).

**Figure 2.**
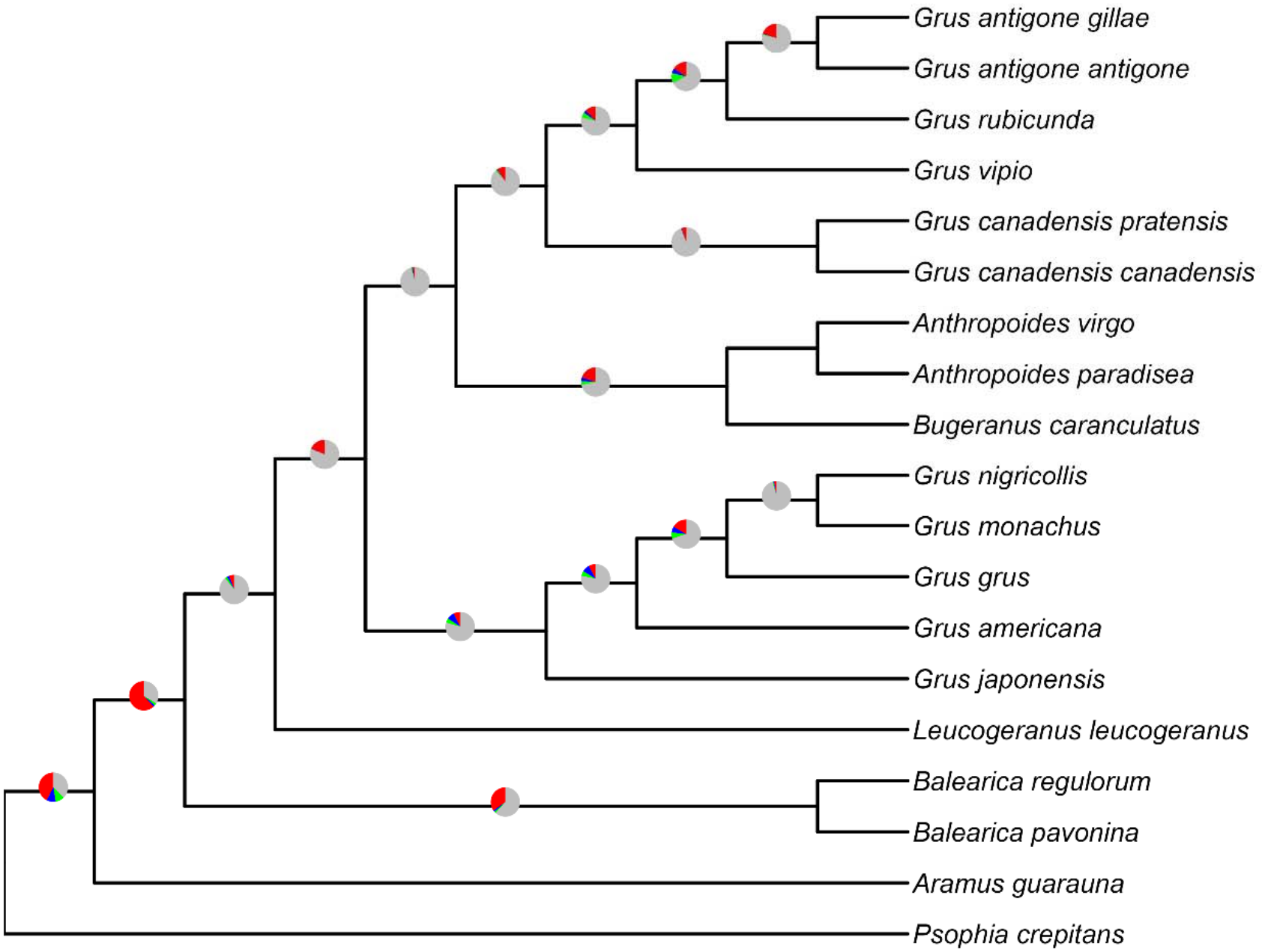
Gene concordance factor analysis for the gblocks-100 dataset. Pie charts represent the proportion of gene trees concordant and discordant with the primary topology. Red represents concordant gene trees; blue and green represent discordance concordant with the top two nearest-neighbor interchange rearrangements; gray represents other decisive discordant gene trees.

**Figure 3.**
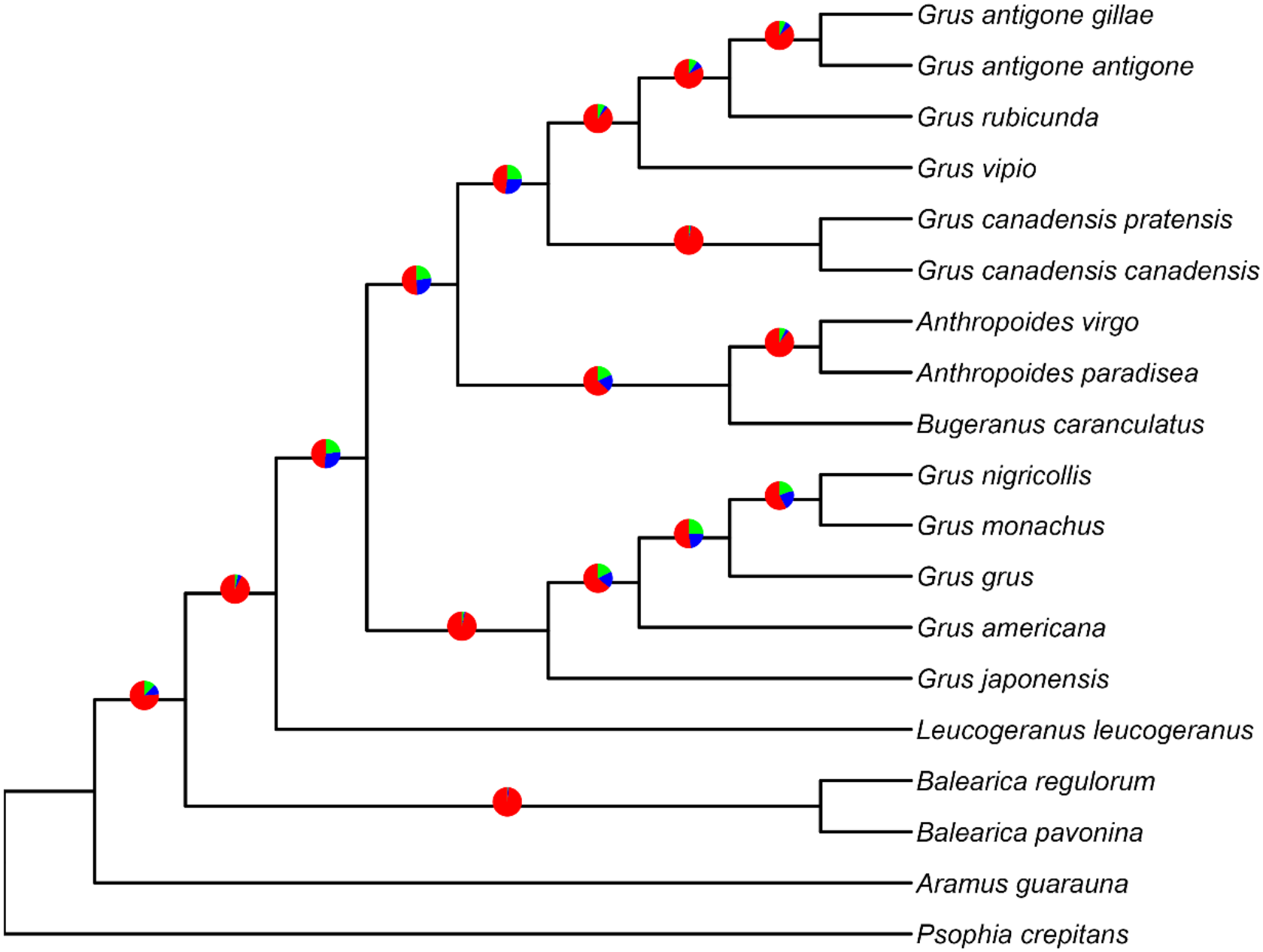
Site concordance factor analysis for the gblocks-100 dataset. Pie charts represent the proportion of decisive sites concordant and discordant with each branch. Red represents concordant sites; blue and green represent sites concordant with the two alternative quartet resolutions.

Divergence-time estimates varied only slightly among BEAST analyses using different numbers of loci, with the 500- and 1,000-locus estimates more similar to one another than to the 200-locus estimates. In the 1,000-locus analysis, the mean tMRCA of extant Gruinae was approximately 8.2 Ma, and the mean tMRCA of Gruoidea (Gruidae + Aramidae + Psophiidae) was approximately 57.9 Ma (Figure 4). The time-calibrated tree placed the origin of Gruidae in the early Oligocene at approximately 32.1 Ma, the divergence between Balearicinae and Gruinae at approximately 21 Ma, and the radiation of extant gruine species groups between approximately 6.5 and 9 Ma.

**Figure 4.**
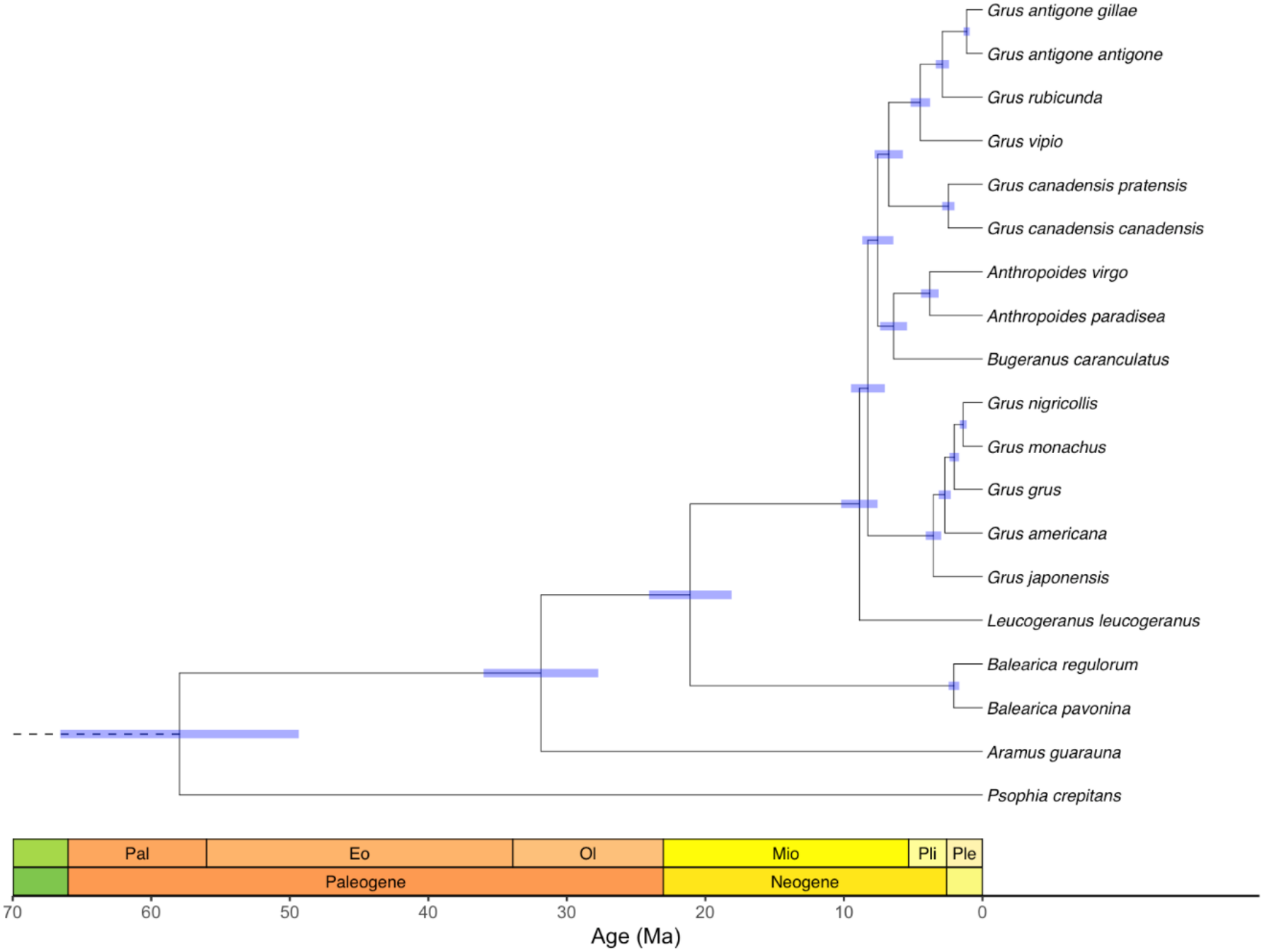
Time-calibrated crane phylogeny, including Limpkin and Grey-winged Trumpeter outgroups, inferred using the 1,000-locus SortaDate subset of the gblocks-100 dataset. The x-axis is in millions of years before present. Blue bars indicate 95% highest posterior density intervals for node ages.

All BioGeoBEARS models including the jump parameter fit the data substantially better than their equivalents without the jump parameter (Table 4). The two best-supported models, DEC+j and DIVALIKE+j, had similar AICc values and yielded broadly similar reconstructions. Differences between these models were minor. DIVALIKE+j assigned a higher probability that the ancestor of the two Sandhill Crane subspecies was North American, whereas DEC+j assigned a higher probability to a North America + Asia range. DIVALIKE+j assigned a higher probability that the ancestor of all cranes occupied Africa + Asia, whereas DEC+j assigned approximately equal probability to Africa, Asia, and Africa + Asia. Both models supported an Asian origin for most gruines and inferred founder-event colonization of North America by G. canadensis and G. americana and Australia by *G. rubicunda* and *G. a. gillae* as important components of crane biogeographic history (Figure 5).

**Figure 5.**
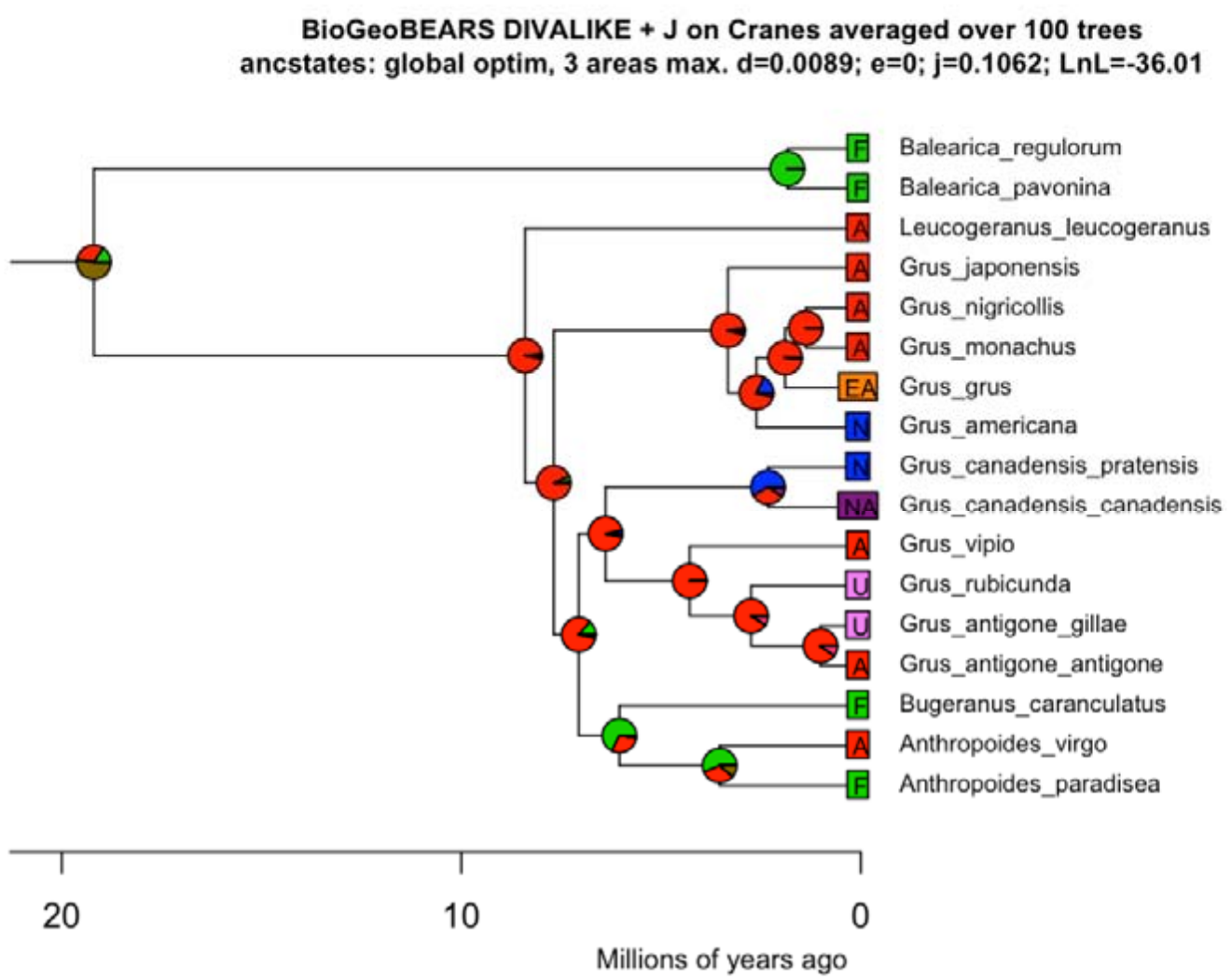
Ancestral area reconstruction under the DIVALIKE+j model. Pie charts represent the relative probabilities that the preceding branch occupied different areas or combinations of areas. Model parameters: d = 0.0089; j = 0.1062. Log likelihood = -36.01. Red = Asia; green = Africa; dark blue = North America; mauve = Australia; orange = Europe + Asia; dark purple = North America + Asia; brown = Africa + Asia.

**Table 4:** Results of BioGeoBEARS analyses averaged across 100 posterior trees. LnL = log likelihood; Parameters = parameter count; d = dispersal parameter; e = extinction parameter; j = founder-event or jump parameter; AICc = Akaike information criterion corrected for sample size.

| **Model** | **LnL** | **Parameters** | **d** | **e** | **j** | **AICc** |
|---|---|---|---|---|---|---|
| DEC | -39.79 | 2 | 0.015 | 1.00E-12 | NA | 84.33 |
| DEC+J | -35.28 | 3 | 0.0075 | 1.00E-12 | 0.11 | 78.16 |
| DIVALIKE | -43.01 | 2 | 0.022 | 1.00E-12 | NA | 90.77 |
| DIVALIKE+J | -36.01 | 3 | 0.0089 | 1.00E-12 | 0.11 | 79.62 |
| BAYAREALIKE | -40.35 | 2 | 0.0064 | 0.058 | NA | 85.45 |
| BAYAREALIKE+J | -37.52 | 3 | 0.0036 | 1.00E-12 | 0.051 | 82.64 |

## DISCUSSION

These nuclear phylogenomic results support many of the same crane relationships recovered from whole mitochondrial genomes (Krajewski et al. 2010), including the Pacific Rim clade. The major exception is the placement of the Anthropoides species group. In the mitochondrial topology, Anthropoides was sister to the Americana species group, whereas the nuclear UCE analyses recover Anthropoides as sister to the Pacific Rim clade. Both AU and SH tests exclude the mitochondrial topology from the nuclear confidence sets, supporting the nuclear placement of Anthropoides. The discordance between mitochondrial and nuclear topologies is plausibly explained by incomplete lineage sorting during the rapid early radiation of Gruinae. Short branches at the base of Gruinae provide exactly the conditions under which a single linked marker, including the mitochondrial genome, may differ from the species tree. Site concordance factors further support this interpretation because sites concordant with the two alternative quartet resolutions occur at approximately equal frequencies along the gruine backbone, the expectation under incomplete lineage sorting (Lanfear and Hahn 2024).

The ASTRAL results emphasize the challenges of using individual UCE gene trees for species tree inference when many loci contain limited phylogenetic information. Although the complete UCE dataset contains enough information to infer a strongly supported species tree, individual loci may lack enough phylogenetic information to estimate accurate gene trees (Hosner et al. 2016). Filtering loci by parsimony-informative sites increased the average amount of phylogenetic information per locus and caused ASTRAL to converge on the primary topology. The corresponding reduction in Robinson-Foulds distances among locus trees and between locus trees and the primary topology is consistent with improved gene-tree accuracy after filtering (Figures S15 -S22).

The divergence-time analysis places the split between balearicine and gruine cranes at approximately 21 Ma. This is about 10 million years more recent than the estimate in Krajewski et al. (2010), but closer to the estimate of slightly less than 20 Ma from the avian tree of (Stiller et al. 2024). The estimated radiation of extant gruine species groups at approximately 6.5-9 Ma is also more recent than the 10-13 Ma estimate of Krajewski et al. (2010). These differences likely reflect both marker choice and fossil calibration. Some fossils previously considered part of the gruine lineage are no longer interpreted as cranes, which changes appropriate node-age priors. In addition, Krajewski et al. (2010) used a hard minimum age of 12 Ma for the divergence between the Siberian Crane and other gruines, and their inferred mean node age lies close to that bound. Updated fossil interpretation combined with a multilocus nuclear dataset should therefore provide an improved temporal scaffold for crane diversification.

The BioGeoBEARS analyses and divergence-time estimates together suggest a history in which the early diversification of Gruinae occurred primarily in Asia, followed by repeated intercontinental dispersal. The split between balearicines and gruines occurred near 20 Ma and is reconstructed with uncertainty between Asia, Africa, or a combined Africa + Asia range. The major radiation of gruines occurred between approximately 6.5 and 9 Ma and likely took place in Asia. This interval broadly overlaps late Miocene cooling and the formation of near-modern terrestrial ecosystems (Herbert et al. 2016), as well as hydroclimatic and plant-community shifts in Asia (Liu et al. 2016; Holbourn et al. 2018). Because these changes involved a general trend toward drier climates in parts of Asia (Sun et al. 2015), shifts in wetland distributions could have fragmented crane habitats and contributed to lineage diversification.

Several intercontinental movements inferred in the biogeographic analyses correspond to plausible geologic events. Within the Antigone species group, the Brolga diverged from the Sarus Crane around 2.9 Ma, and the Australian Sarus Crane lineage is inferred to have colonized Australia later, around 1.1 Ma. Both events could have been facilitated by repeated exposure of the Sunda shelf during glacial periods (Auer et al. 2019), and some evidence suggests that Sundaland may have been exposed more continuously before 400,000 years ago (Sarr et al. 2019). The Sandhill Crane lineage diverged from Asian relatives near 6.8 Ma, consistent with isolation associated with the first opening of the Bering (Marincovich and Gladenkov 1999; Gladenkov et al. 2002). The estimated 2.5 Ma split between the two *G. canadensis* subspecies sampled here is older than, but broadly consistent with, mitochondrial control-region evidence for deep divergence within Sandhill Cranes (Rhymer et al. 2001) and may have been influenced by the onset of Pleistocene glacial cycles (Hirase et al. 2016).

The Americana species group appears to have radiated more recently than other gruine lineages, with major divergences between approximately 1.3 and 3.5 Ma. Most speciation in this clade likely occurred in Asia during the transition into repeated Quaternary glacial cycles. Cycles of wet and dry climate in eastern Asia over the past 3.5 million years were associated with the expansion of open habitat and southern retreat of woodlands (Zhou et al. 2023), potentially promoting range shifts and isolation among crane lineages. During this same interval, the Whooping Crane lineage reached North America around 2.7 Ma, approximately 4 million years after the Sandhill Crane lineage, likely through dispersal across periodically exposed Beringia.

The Anthropoides species group is inferred to have colonized Africa around 6.4 Ma. The specific climatic or geologic mechanism facilitating this movement is unclear. One plausible scenario is that the ancestor of this species group expanded into suitable African habitat, followed by a later return to Asia by the ancestor of Demoiselle Crane around 3.8 Ma. The persistence of African wintering ranges in some Demoiselle Cranes is consistent with an evolutionary history involving movements between Africa and Asia.

The biogeographic history reconstructed here remains somewhat incomplete because some fossil cranes were not included directly in the ancestral range analysis. For example, Balearica exigua was present in North America around 10 Ma (Feduccia and Voorhies 1992), and incorporating it could change the reconstructed ancestral range for the Balearicinae. Similarly, the late Miocene German fossil described by Mayr et al. (2020) likely represents a lineage near the base of the modern gruine radiation and indicates that some gruines were present in Europe approximately 11 Ma, despite the limited representation of extant gruines in Europe today. Future analyses incorporating fossil occurrence data directly into biogeographic models would provide a more complete picture. Nonetheless, the present study provides the most complete phylogenomic and biogeographic reconstruction of cranes to date and establishes a framework for future comparative work on crane evolution, ecology, and conservation.

Since the publication of Krajewski et al. 2010, bird taxonomic authorities have differed in whether and how they revise crane classification. The Handbook of the Birds of the World and BirdLife International Checklist of the Birds of the World v10, which is used by the IUCN Red List, retains the taxonomy in use when the Krajewski et al. mitochondrial phylogeny was published (HBW and BirdLife International 2026). In contrast, recent versions of the Howard and Moore Checklist of Birds of the World, the eBird/Clements Checklist, and the International Ornithological Congress (IOC) World Bird List have adopted broadly similar changes to the older taxonomy (Clements et al. 2025; Gill et al. 2025; The Howard & Moore Complete Checklist of the Birds of the World 2026). All three authorities assign the species in the “Pacific Rim” clade to the genus Antigone. This treatment corresponds to a monophyletic group in both the Krajewski et al. 2010 phylogeny and is compatible with the nuclear phylogeny recovered here. However, these authorities also transfer the Anthropoides species group to Grus. Although that circumscription makes *Grus* monophyletic under the Krajewski et al. 2010 topology, it renders *Grus* paraphyletic under the phylogeny recovered in this study. In view of the inherent difficulty of obtaining a reliable species tree for the gruine radiation, attempts to capture the results of single analyses with revised nomenclatures can only lead to classificatory instability. We therefore recommend that the genus names *Anthropoides* and *Bugeranus* be recognized for the Stanley + Demoiselle and Wattled Cranes, respectively (Sharpe 1894; Blaauw 1897). Under that arrangement, the Americana species group would remain as the only extant members of *Grus* and *Grus* would once again be monophyletic.

## ACKNOWLEDGMENTS

We thank the International Crane Foundation for providing blood samples from which our DNAs were extracted. We also Frank E. Anderson, John D. Reeve, F. Agustin Jimenez, and Kurt Neubig for guidance and feedback on the dissertation chapter from which this manuscript was developed.

## Data Availability

Data is available upon request to the corresponding author. Raw sequencing reads are available under SRA XXXXXX on the NCBI sequence read archive. (Will be updated on submission to NCBI)

