## Supplemental Materials for "Phylogeny and Diversification of Cranes (Gruiformes: Gruidae) Based on Whole Genome Markers"

Table S1: DNA extracts used in this study. The CK sample ID refers to sample IDs assigned by Dr. Carey Krajewski during DNA extraction. ICF numbers were assigned to individuals by the International Crane Foundation. UWZM numbers are specimen numbers assigned by the University of Wisconsin Zoological Museum.

| **Species** | **CK Sample ID** | **Specimen External ID / Source** |
| --- | --- | --- |
| Anthropoides paradisea | CK10 | ICF 4-7, UWZM 739 |
| Anthropoides virgo | CK11 | ICF 3-12, UWZM 267 |
| Aramus guarauna | CK278 | P. Houde (L. Okala, FL) |
| Balearica pavonina | CK79 | ICF 1-9 |
| Balearica regulorum | CK9 | ICF 2-18, UWZM 729 |
| Bugeranus caranculatus | CK13 | ICF 5-7 |
| Grus americana | CK3 | Ptxnt 83004 |
| Grus antigone antigone | CK77 | ICF 8-45 |
| Grus antigone gillae | CK5 | ICF 8-28, UWZM 630 |
| Grus canadensis canadensis | CK108 | Ft. Worth Zoo |
| Grus canadensis pratensis | CK7 | ICF 7-31, UWZM 638 |
| Grus grus | CK12 | ICF 11-16, UWZM 270 |
| Grus japonensis | CK6 | ICF 15-38, UWZM 637 |
| Grus monachus | CK16 | ICF 12-21 |
| Grus nigricollis | CK48 | ICF 14-2 |
| Grus rubicunda | CK8 | ICF 9-8, UWZM 704 |
| Grus vipio | CK1 | ICF 10-02 |
| Leucogeranus leucogeranus | CK2 | ICF 6-6 |
| Psophia crepitans | CK4 | Brkfld 10032 |

Table S2: Assemblies and probe matching from PHYLUCE pipeline.

| **Sample** | **Contigs matched to probes** | **Percent of contigs matched to probes** | **Total Contigs** | **Duplicate probe matches** | **UCE loci removed for matching multiple contigs** | **Contigs removed for matching multiple UCE loci** |
| --- | --- | --- | --- | --- | --- | --- |
| Anthropoides_paradisea | 3819 | 1.33% | 286447 | 0 | 1024 | 69 |
| Anthropoides_virgo | 4832 | 4.68% | 103262 | 0 | 119 | 44 |
| Aramus_guarauna | 4238 | 1.79% | 236867 | 0 | 610 | 107 |
| Balearica_pavonina | 4671 | 22.95% | 20356 | 0 | 156 | 111 |
| Balearica_regulorum | 4662 | 22.65% | 20582 | 0 | 161 | 114 |
| Bugeranus_caranculatus | 4098 | 1.58% | 260190 | 0 | 739 | 114 |
| Grus_americana | 4715 | 35.14% | 13418 | 0 | 154 | 89 |
| Grus_antigone_antigone | 4647 | 29.40% | 15805 | 0 | 165 | 125 |
| Grus_antigone_gillae | 4409 | 2.26% | 195115 | 0 | 499 | 83 |
| Grus_canadensis_canadensis | 4707 | 26.96% | 17456 | 0 | 165 | 89 |
| Grus_canadensis_pratensis | 4745 | 29.20% | 16250 | 0 | 99 | 104 |
| Grus_grus | 4808 | 34.94% | 13759 | 0 | 84 | 73 |
| Grus_japonensis | 4781 | 28.38% | 16847 | 0 | 92 | 91 |
| Grus_monachus | 4338 | 1.53% | 284157 | 0 | 479 | 132 |
| Grus_nigricollis | 4303 | 1.58% | 272287 | 0 | 548 | 109 |
| Grus_rubicunda | 4583 | 1.38% | 332471 | 0 | 278 | 102 |
| Grus_vipio | 4475 | 1.52% | 294803 | 0 | 363 | 106 |
| Leucogeranus_leucogeranus | 4322 | 1.14% | 377600 | 0 | 560 | 93 |
| Psophia_crepitans | 4228 | 1.12% | 379000 | 0 | 656 | 80 |

**ASTRAL Alternative Tree Topologies**

Tree topologies recovered by ASTRAL when run on datasets that had not been filtered by counts of parsimony-informative sites.

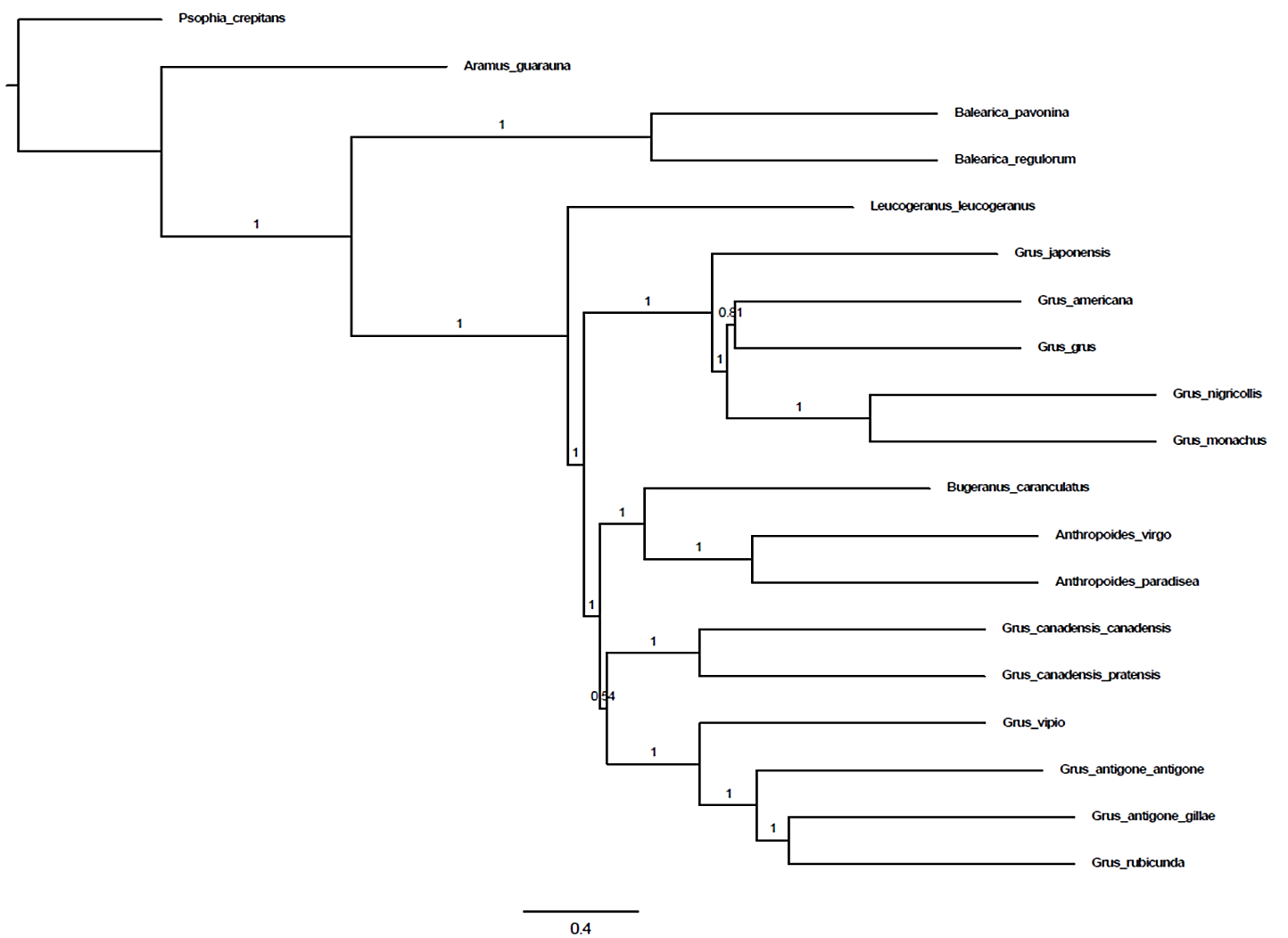

Figure S1: Topology recovered by ASTRAL run on unfiltered gene trees derived from the defaultTrim-75 dataset. This is the same topology recovered when using the defaultTrim-100 dataset, though support values and branch lengths differ slightly. Support values are ASTRAL’s local posterior probability. Branch lengths are relative to coalescent units.

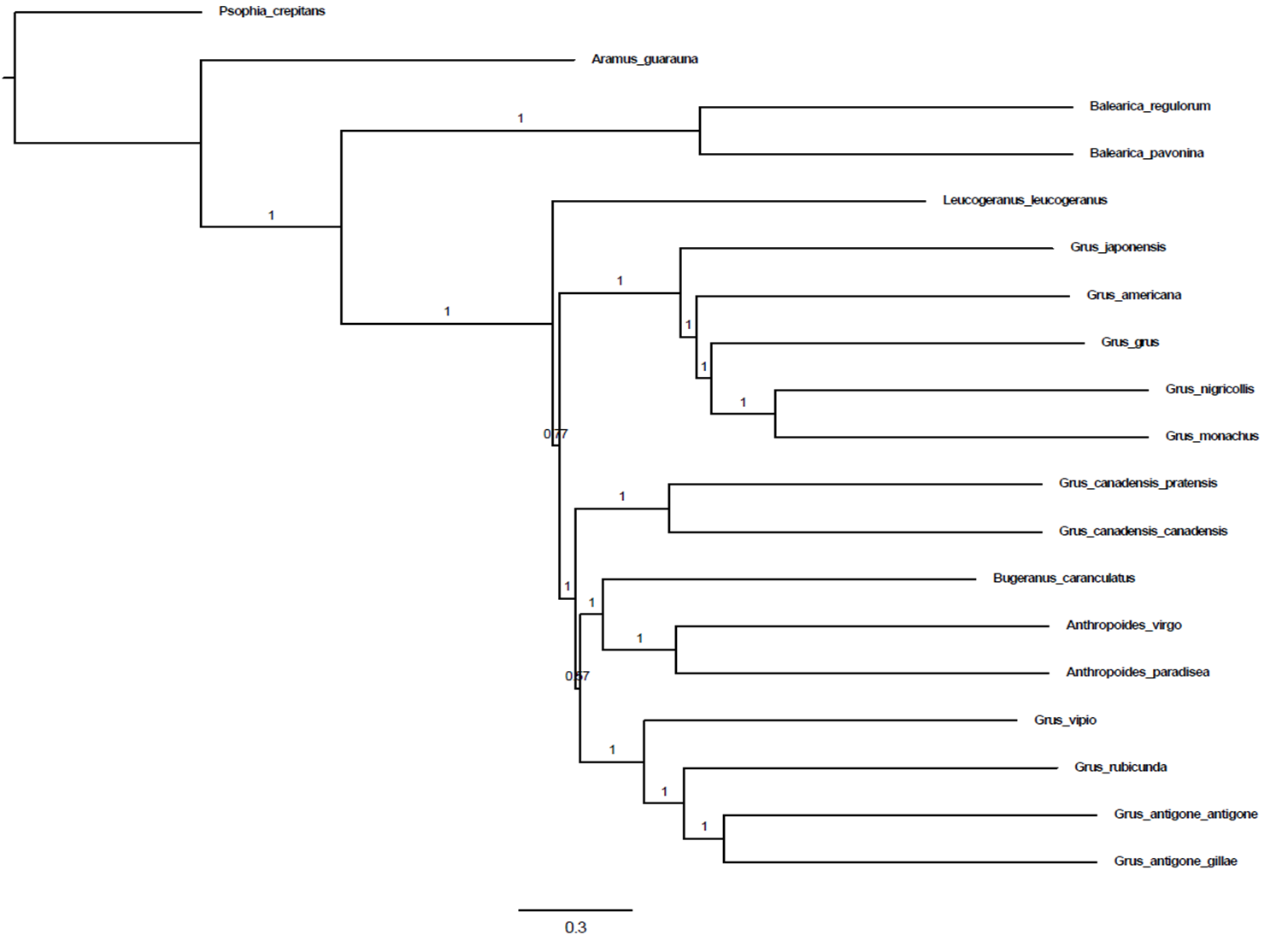

Figure S2: Topology recovered by ASTRAL run on unfiltered gene trees inferred from the gblocks-75 dataset. This is the same topology recovered when using the gblocks-100 dataset, though support values and branch lengths differ slightly. Support values are ASTRAL’s local posterior probability. Branch lengths are relative to coalescent units.

**ASTRAL Species Trees for Datasets Filtered by Counts of Parsimony Informative Site (PIS)**

These are species trees estimated by ASTRAL after filtering loci in each of the four datasets by counts of parsimony-informative sites. Additionally, I performed two more runs where I collapsed weakly supported internal branches in gene trees (<10% bootstrap support and <20% bootstrap support, respectively) resulting in increased support for the primary tree topology.

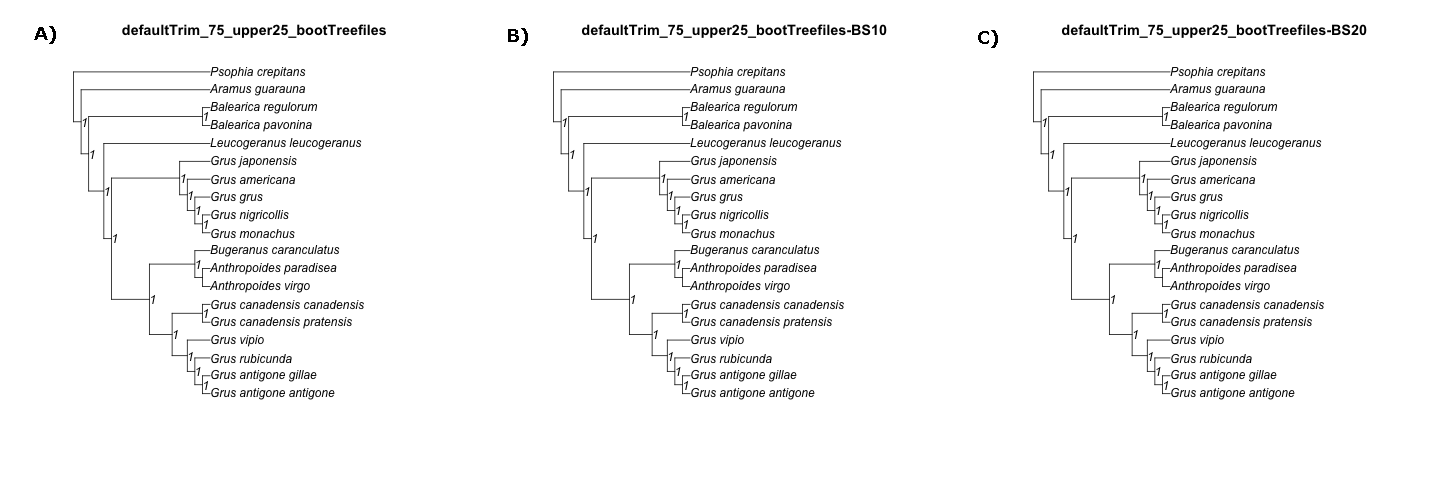

Figure S3: A) Species tree inferred by ASTRAL using gene trees from the defaultTrim-75p dataset after filtering the dataset to only include the top 25% of trees with the most parsimony informative sites. Support values at nodes represent local posterior probability. B) Species tree inferred by ASTRAL using gene trees from the same dataset but with branches with less than 10% bootstrap support collapsed. C) Species tree inferred by ASTRAL using gene trees from the same dataset but with branches with less than 20% bootstrap support collapsed.

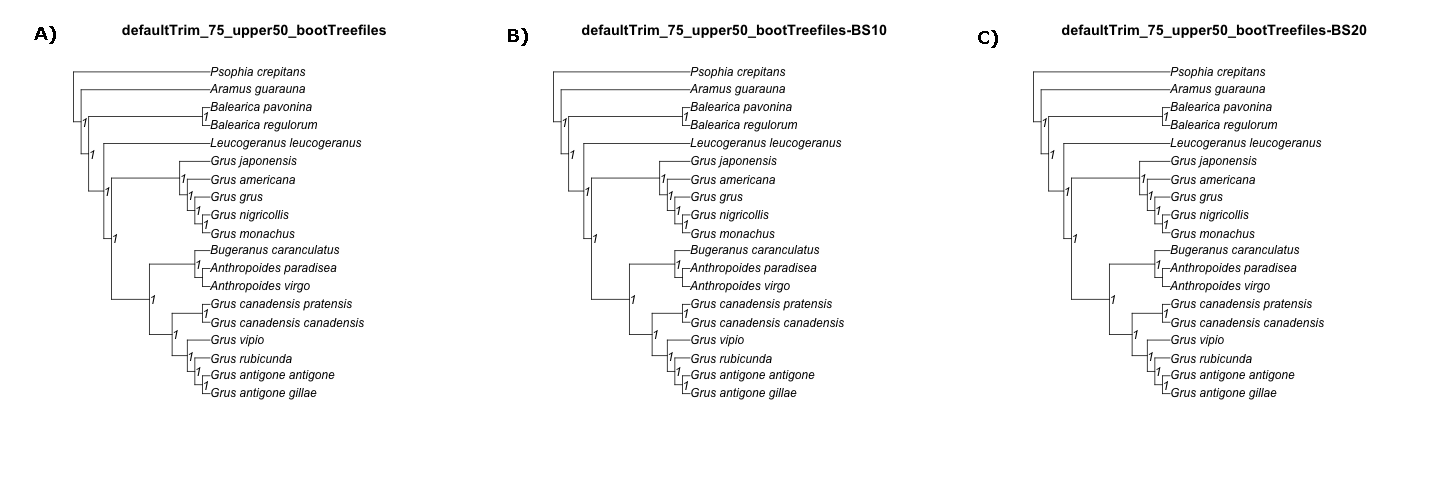

Figure S4: A) Species tree inferred by ASTRAL using gene trees from the defaultTrim-75p dataset after filtering the dataset to only include the top 50% of trees with the most parsimony informative sites. Support values at nodes represent local posterior probability. B) Species tree inferred by ASTRAL using gene trees from the same dataset but with branches with less than 10% bootstrap support collapsed. C) Species tree inferred by ASTRAL using gene trees from the same dataset but with branches with less than 20% bootstrap support collapsed.

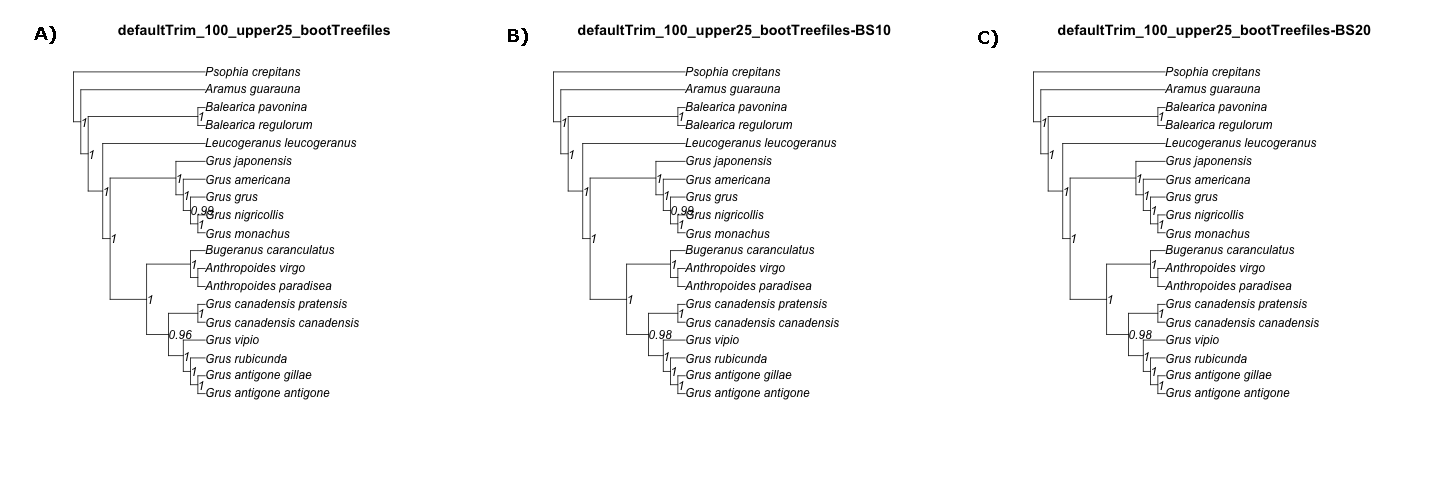

Figure S5: A) Species tree inferred by ASTRAL using gene trees from the defaultTrim-100p dataset after filtering the dataset to only include the top 25% of trees with the most parsimony informative sites. Support values at nodes represent local posterior probability. B) Species tree inferred by ASTRAL using gene trees from the same dataset but with branches with less than 10% bootstrap support collapsed. C) Species tree inferred by ASTRAL using gene trees from the same dataset but with branches with less than 20% bootstrap support collapsed.

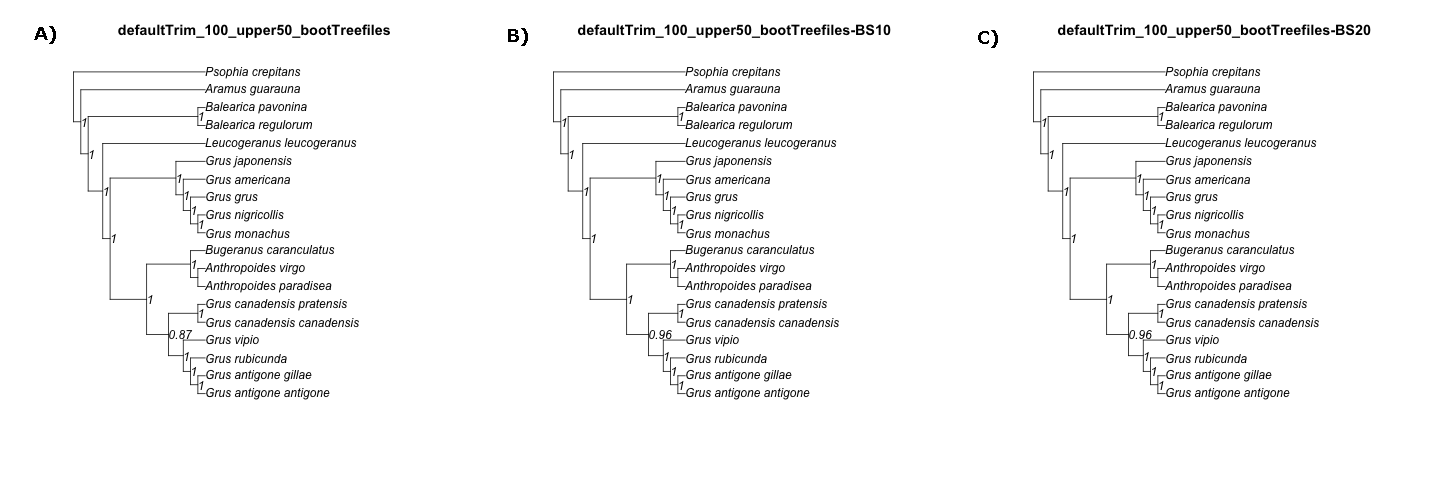

Figure S6: A) Species tree inferred by ASTRAL using gene trees from the defaultTrim-100p dataset after filtering the dataset to only include the top 50% of trees with the most parsimony informative sites. Support values at nodes represent local posterior probability. B) Species tree inferred by ASTRAL using gene trees from the same dataset but with branches with less than 10% bootstrap support collapsed. C) Species tree inferred by ASTRAL using gene trees from the same dataset but with branches with less than 20% bootstrap support collapsed.

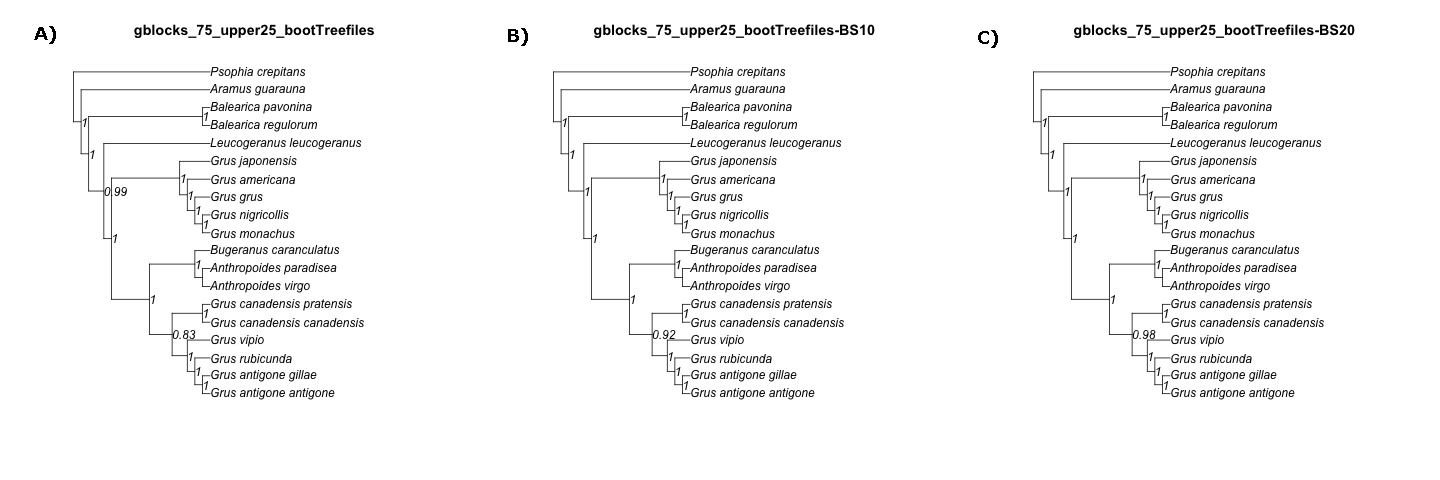

Figure S7: A) Species tree inferred by ASTRAL using gene trees from the gblocks-75p dataset after filtering the dataset to only include the top 25% of trees with the most parsimony informative sites. Support values at nodes represent local posterior probability. B) Species tree inferred by ASTRAL using gene trees from the same dataset but with branches with less than 10% bootstrap support collapsed. C) Species tree inferred by ASTRAL using gene trees from the same dataset but with branches with less than 20% bootstrap support collapsed.

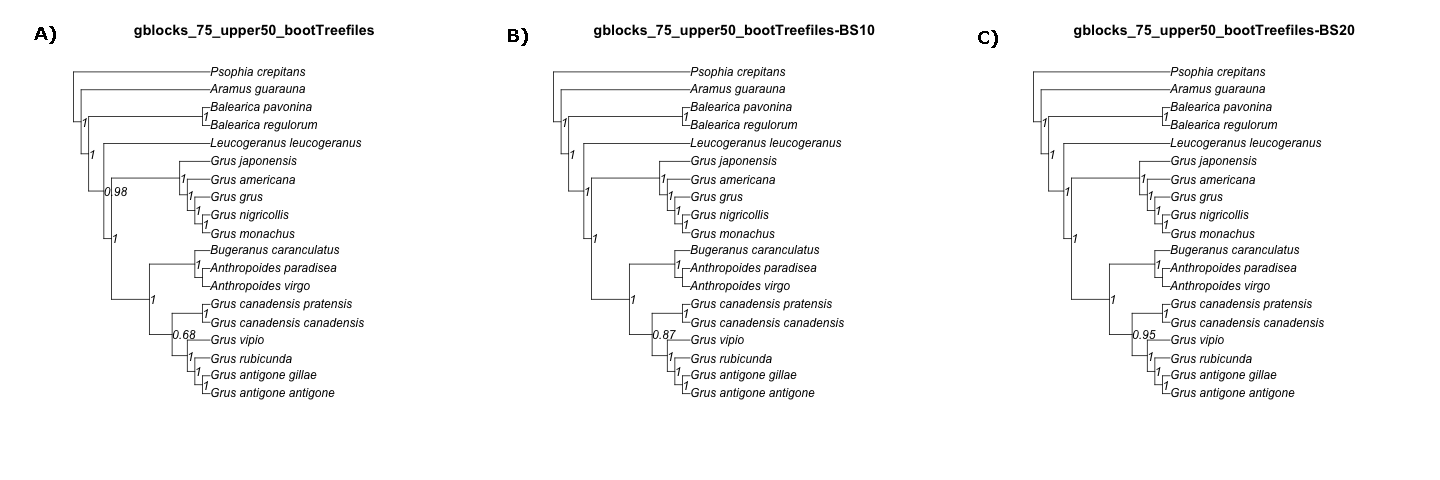

Figure S8: A) Species tree inferred by ASTRAL using gene trees from the gblocks-75p dataset after filtering the dataset to only include the top 50% of trees with the most parsimony informative sites. Support values at nodes represent local posterior probability. B) Species tree inferred by ASTRAL using gene trees from the same dataset but with branches with less than 10% bootstrap support collapsed. C) Species tree inferred by ASTRAL using gene trees from the same dataset but with branches with less than 20% bootstrap support collapsed.

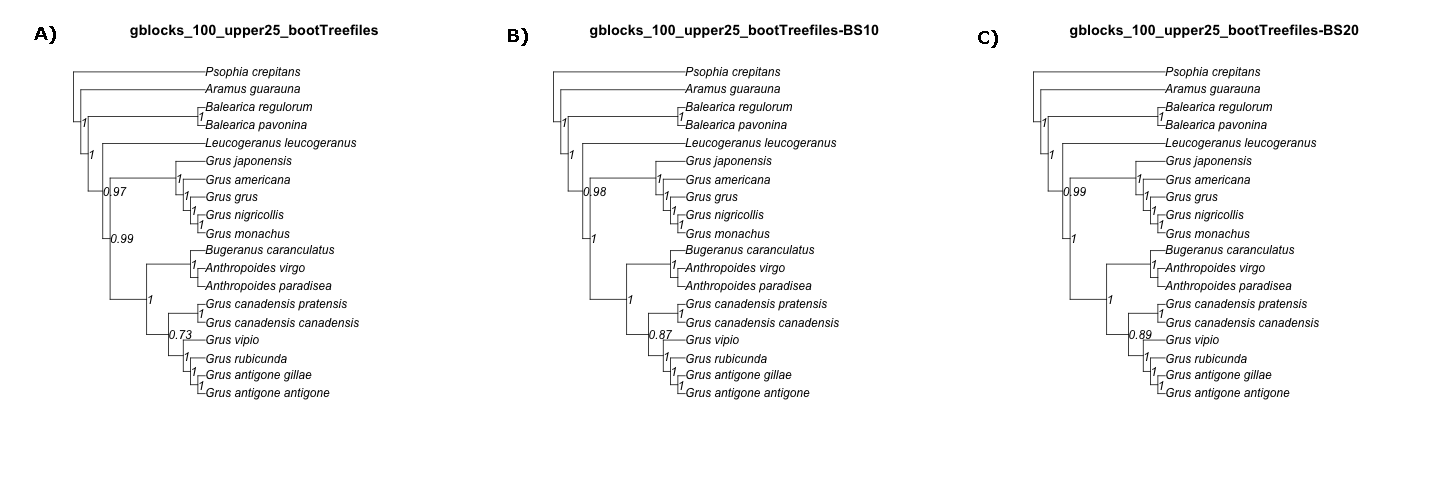

Figure S9: A) Species tree inferred by ASTRAL using gene trees from the gblocks-100p dataset after filtering the dataset to only include the top 25% of trees with the most parsimony informative sites. Support values at nodes represent local posterior probability. B) Species tree inferred by ASTRAL using gene trees from the same dataset but with branches with less than 10% bootstrap support collapsed. C) Species tree inferred by ASTRAL using gene trees from the same dataset but with branches with less than 20% bootstrap support collapsed.

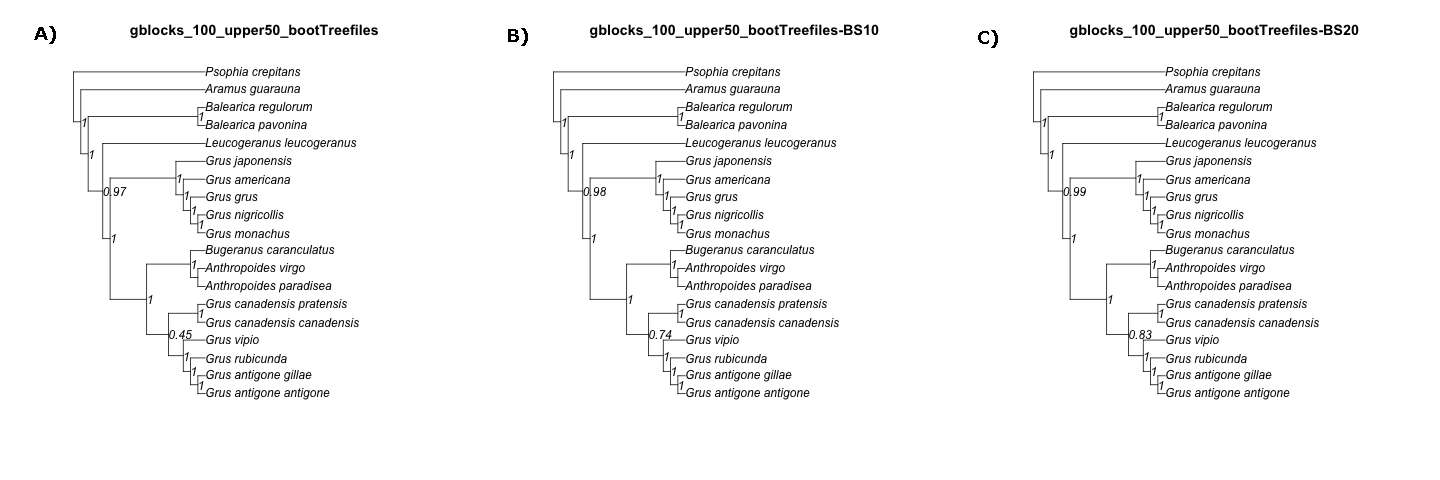

Figure S10: A) Species tree inferred by ASTRAL using gene trees from the defaultTrim-75p dataset after filtering the dataset to only include the top 25% of trees with the most parsimony informative sites. Support values at nodes represent local posterior probability. B) Species tree inferred by ASTRAL using gene trees from the same dataset but with branches with less than 10% bootstrap support collapsed. C) Species tree inferred by ASTRAL using gene trees from the same dataset but with branches with less than 20% bootstrap support collapsed.

**SH Test Strict Consensus Trees**

These are trees obtained by taking the strict consensus of trees not rejected by the SH test for each of the 4 datasets.

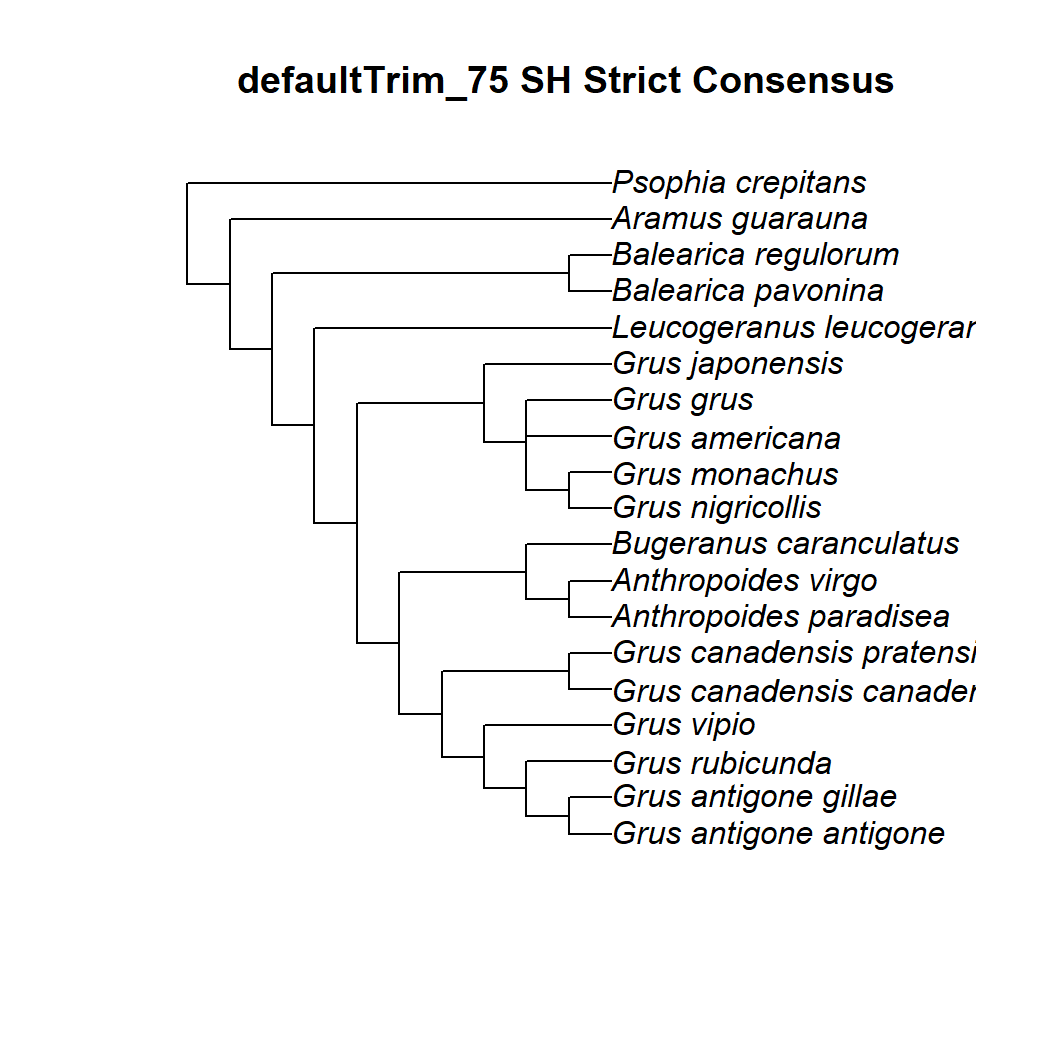

Figure S11: Strict consensus of tree topologies not rejected by the SH test for the defaultTrim-75 dataset.

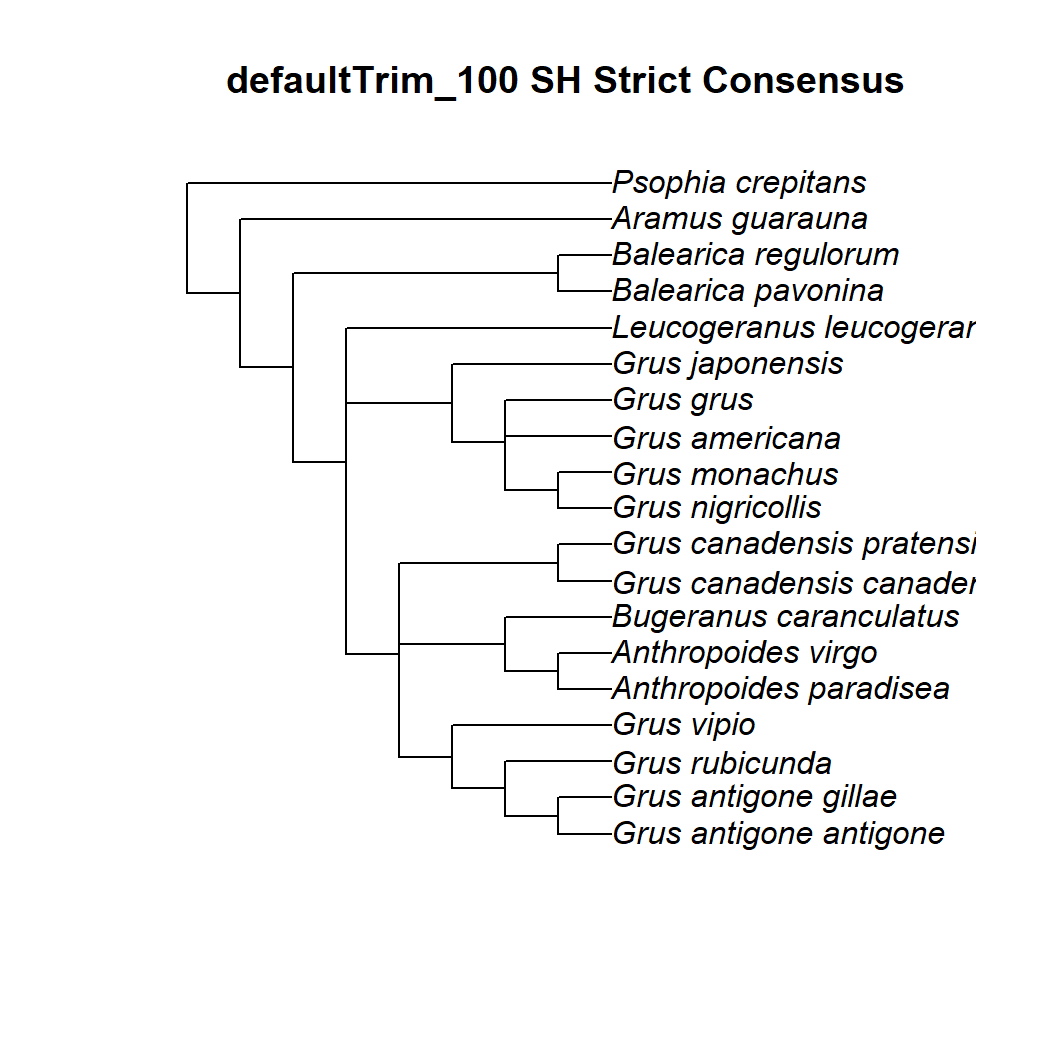

Figure S12: Strict consensus of tree topologies not rejected by the SH test for the defaultTrim-75 dataset.

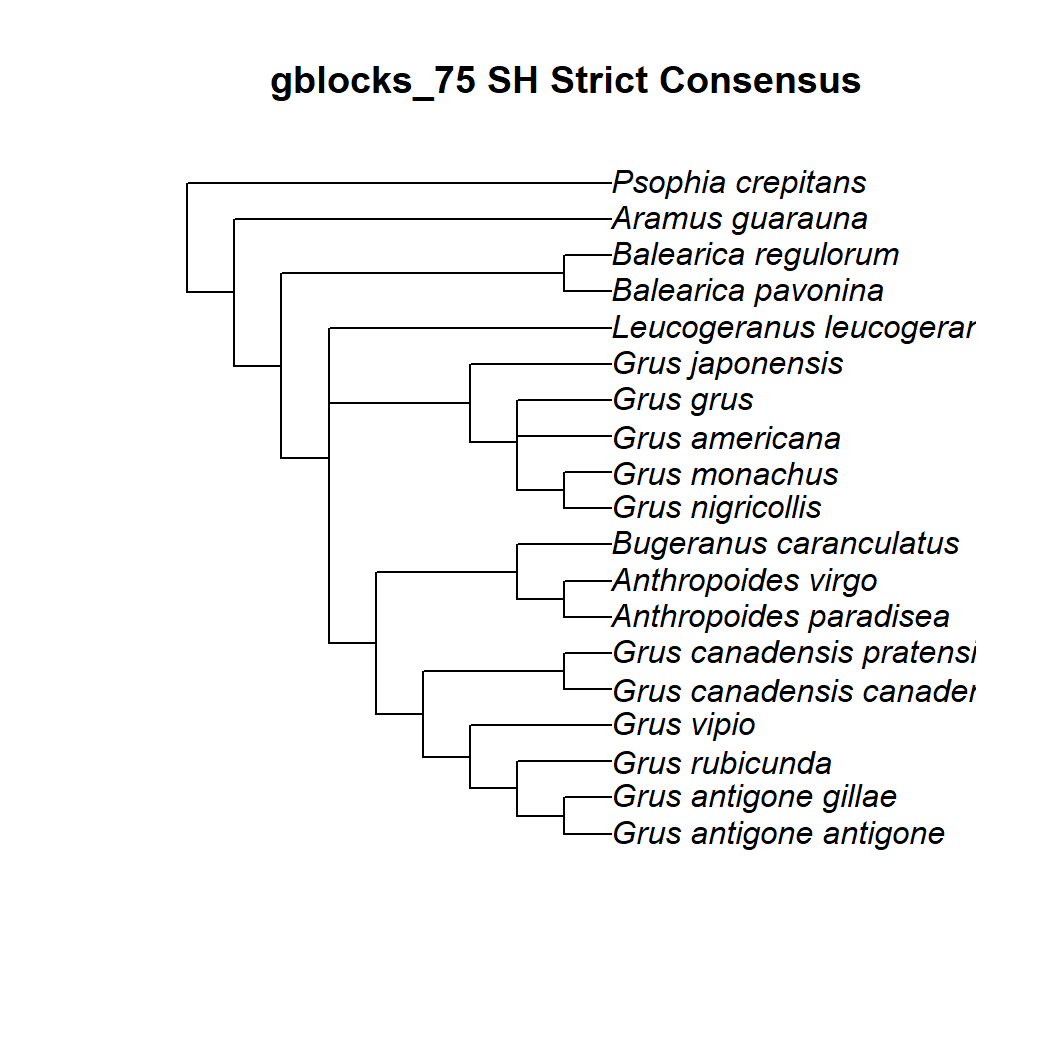

Figure S13: Strict consensus of tree topologies not rejected by the SH test for the gblocks-75 dataset.

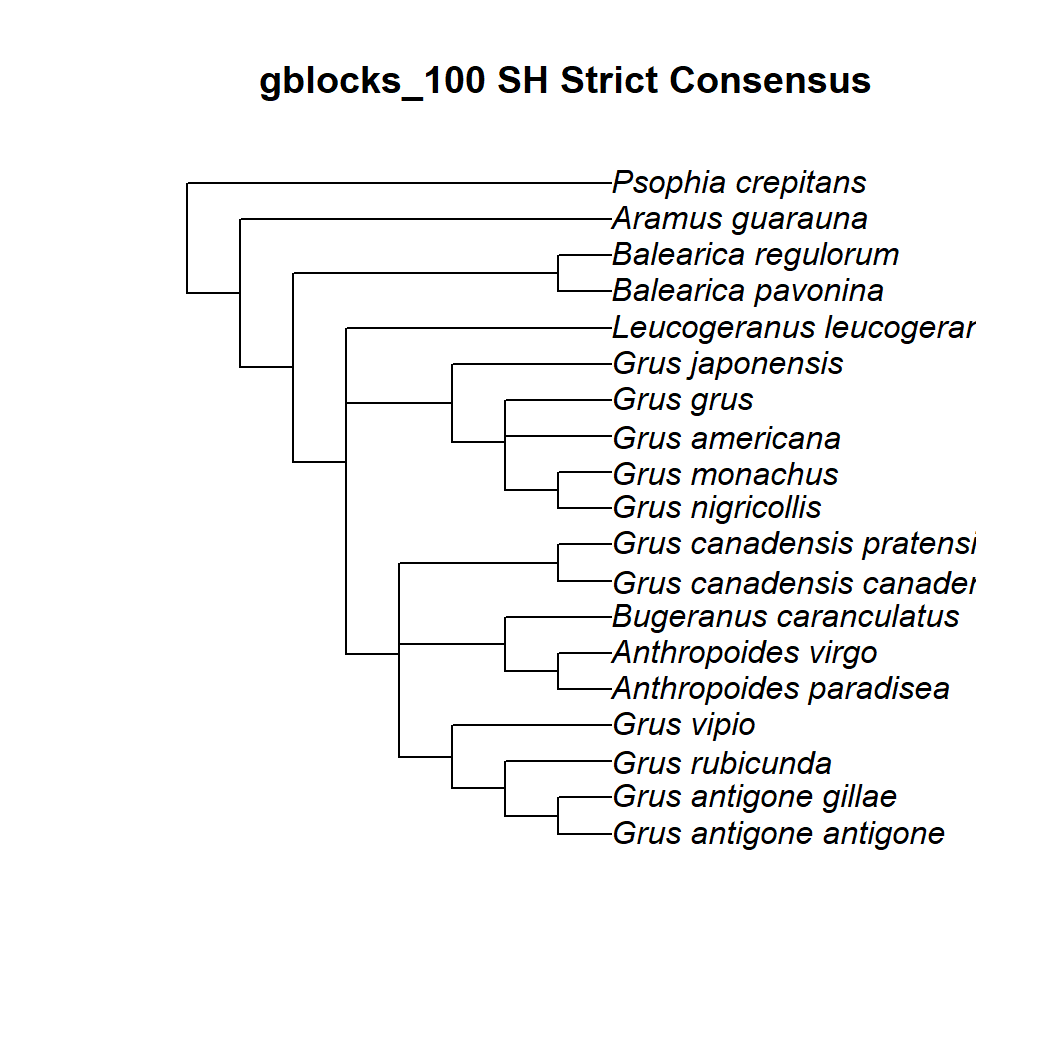

Figure S14: Strict consensus of tree topologies not rejected by the SH test for the gblocks-75 dataset.

**Robinson-Foulds Distances**

These figures show the frequency distribution of generalized Robinson-Foulds distances between genetrees within each dataset and between gene trees in each dataset and the primary topology before and after filtering by counts of parsimony-informative sites.

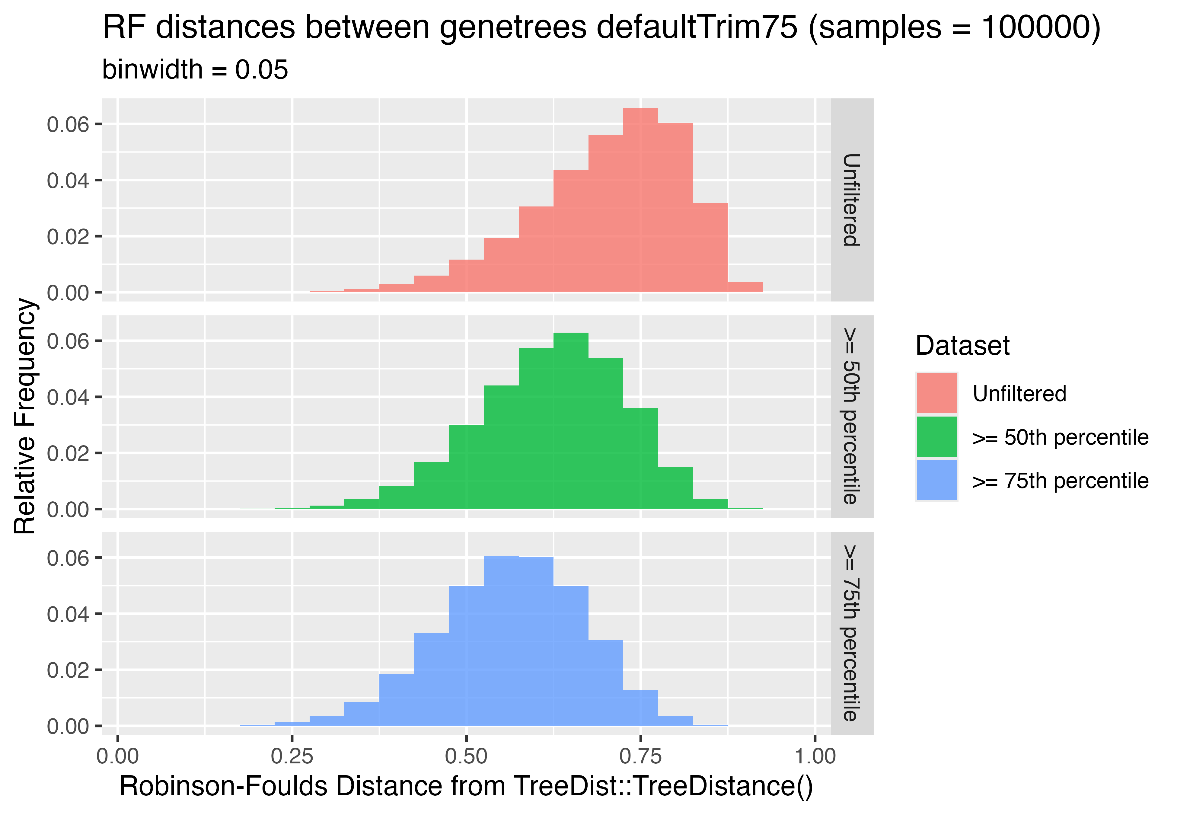

Figure S15: Relative frequencies of Robinson-Foulds distances between 100,000 random pairs of loci trees in the defaultTrim75 dataset for the unfiltered dataset, the dataset including only the top 50% of loci with the most parsimony informative sites (PIS), and the top 25% of loci with the most PIS.

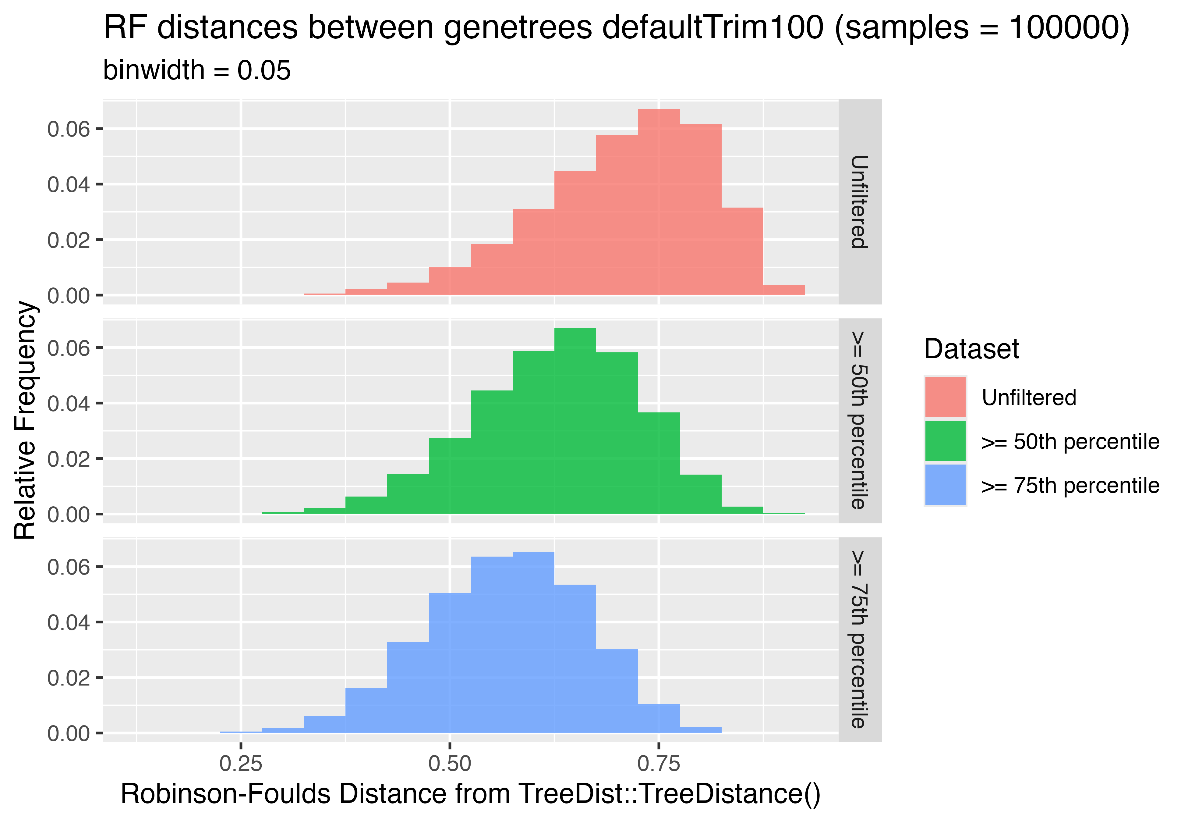

Figure S16: Relative frequencies of Robinson-Foulds distances between 100,000 random pairs of loci trees in the defaultTrim100 dataset for the unfiltered dataset, the dataset including only the top 50% of loci with the most parsimony informative sites (PIS), and the top 25% of loci with the most PIS

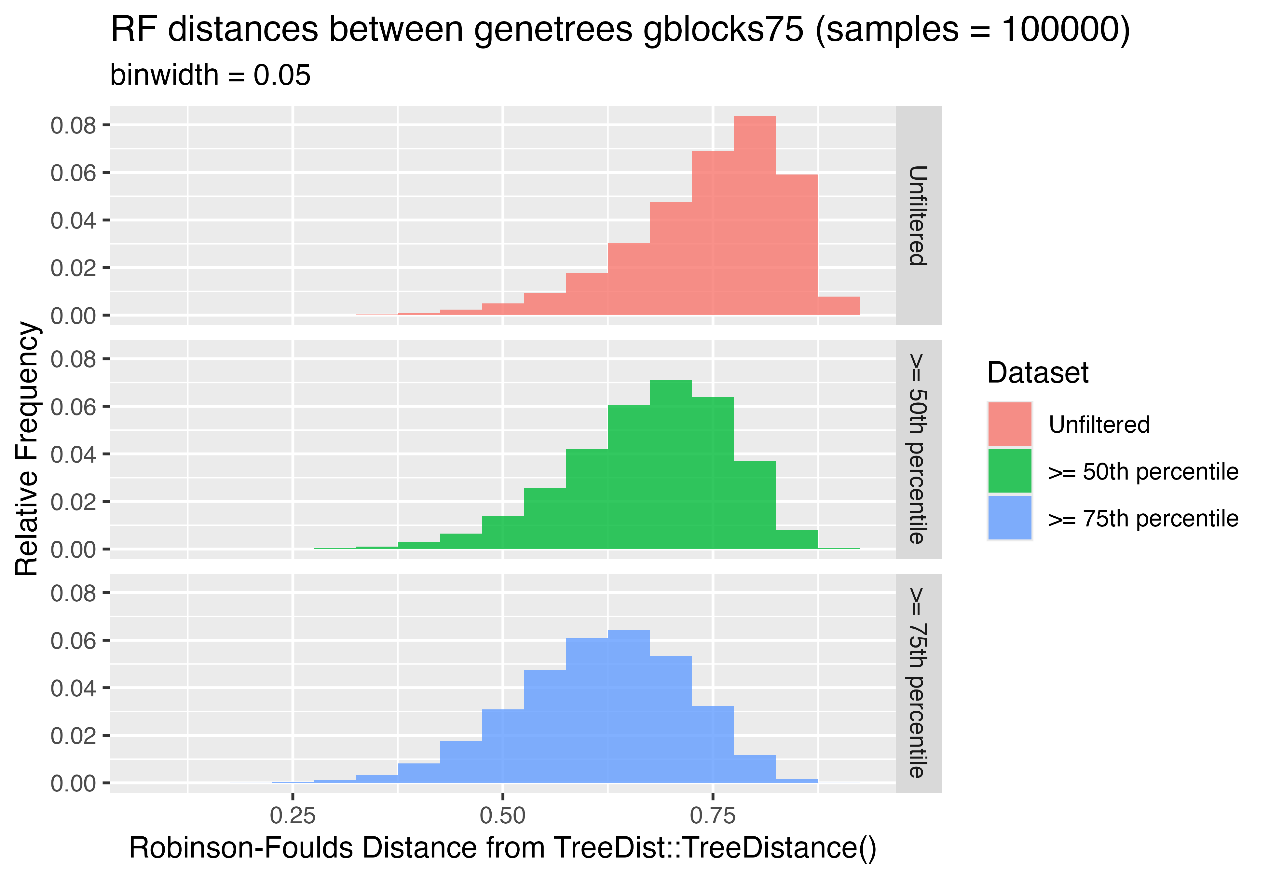

Figure S17: Relative frequencies of Robinson-Foulds distances between 100,000 random pairs of loci trees in the gblocks75 dataset for the unfiltered dataset, the dataset including only the top 50% of loci with the most parsimony informative sites (PIS), and the top 25% of loci with the most PIS

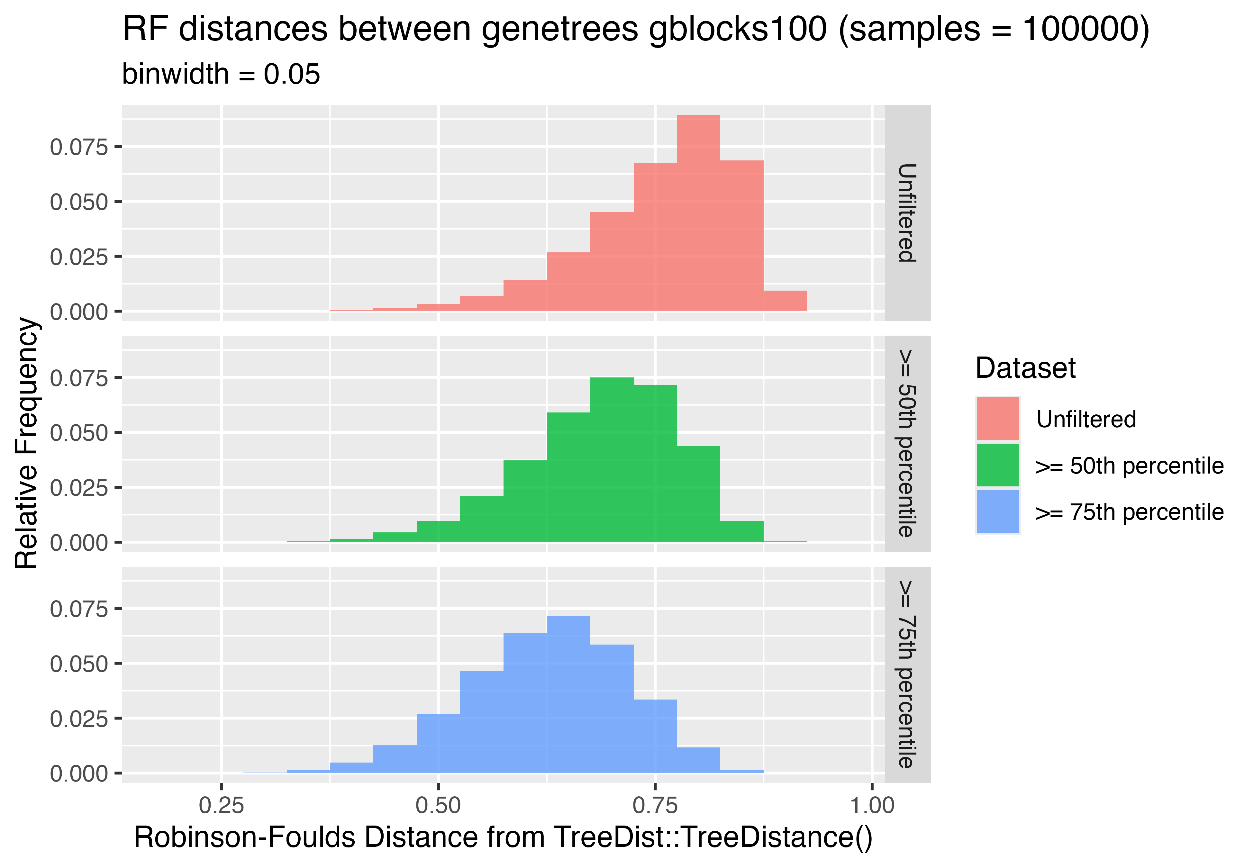

Figure S18: Relative frequencies of Robinson-Foulds distances between 100,000 random pairs of loci trees in the defaultTrim75 dataset for the unfiltered dataset, the dataset including only the top 50% of loci with the most parsimony informative sites (PIS), and the top 25% of loci with the most PIS

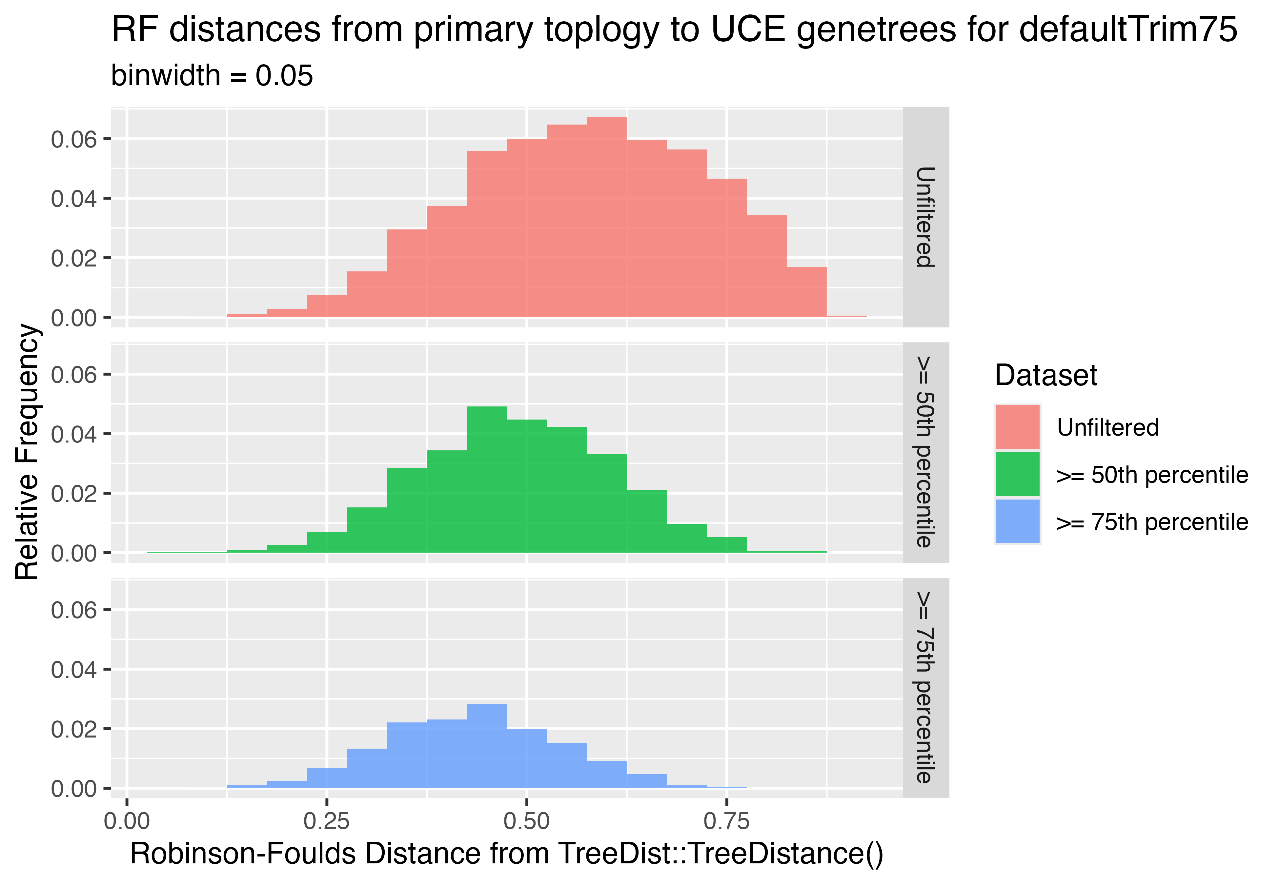

Figure S19: Relative frequencies of Robinson-Foulds distances all loci trees and the primary topology in the defaultTrim75 dataset for the unfiltered dataset, the dataset including only the top 50% of loci with the most parsimony informative sites (PIS), and the top 25% of loci with the most PIS

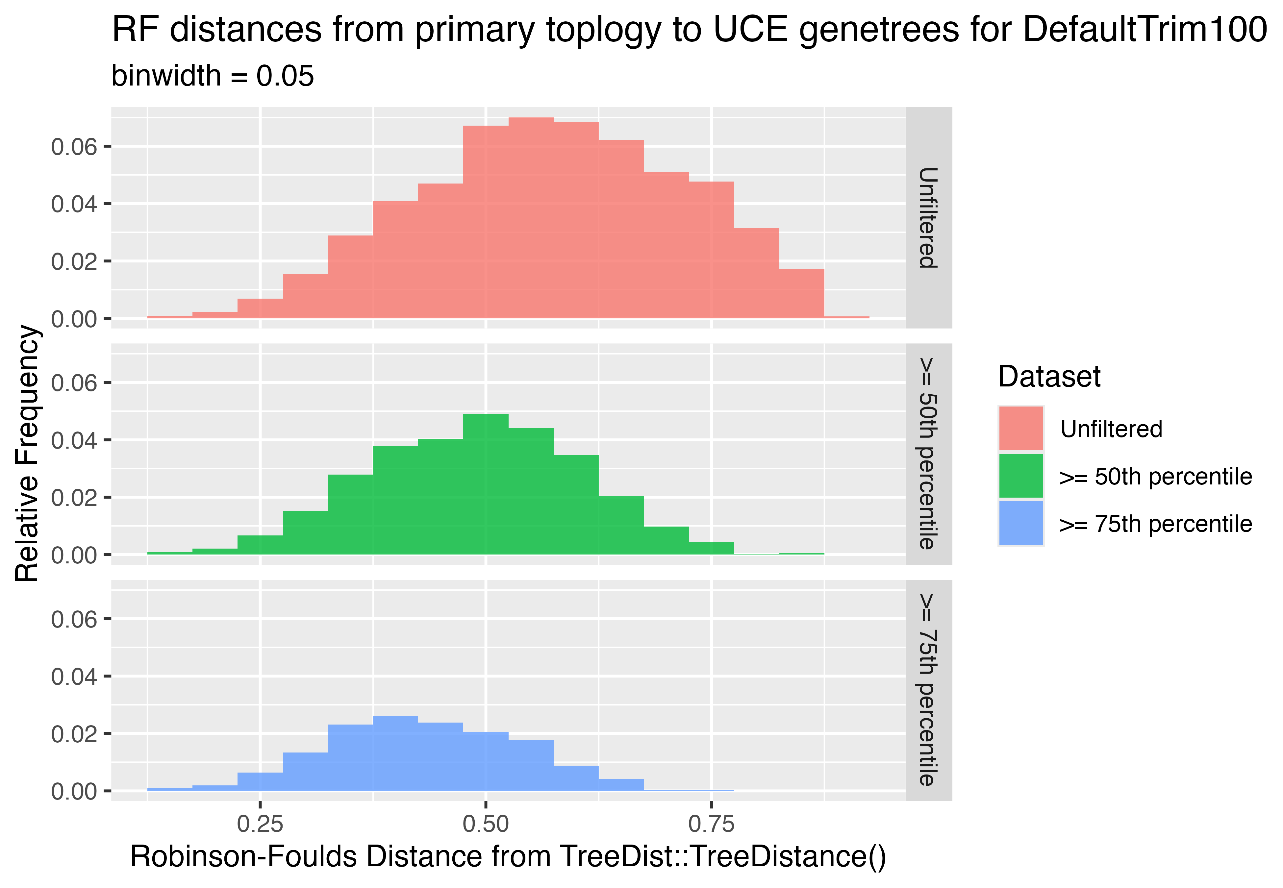

Figure S20: Relative frequencies of Robinson-Foulds distances all loci trees and the primary topology in the defaultTrim100 dataset for the unfiltered dataset, the dataset including only the top 50% of loci with the most parsimony informative sites (PIS), and the top 25% of loci with the most PIS

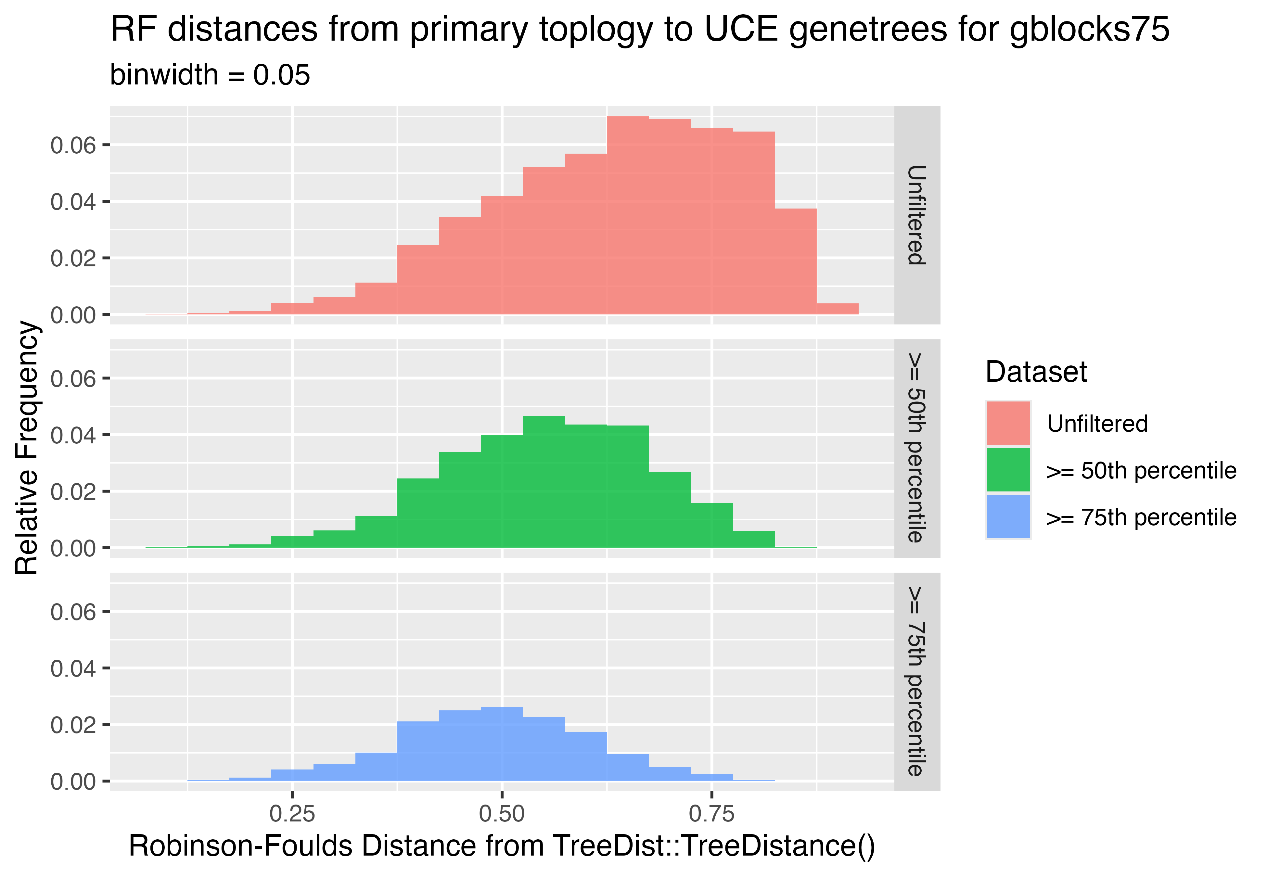

Figure S21: Relative frequencies of Robinson-Foulds distances all loci trees and the primary topology in the gblocks75 dataset for the unfiltered dataset, the dataset including only the top 50% of loci with the most parsimony informative sites (PIS), and the top 25% of loci with the most PIS

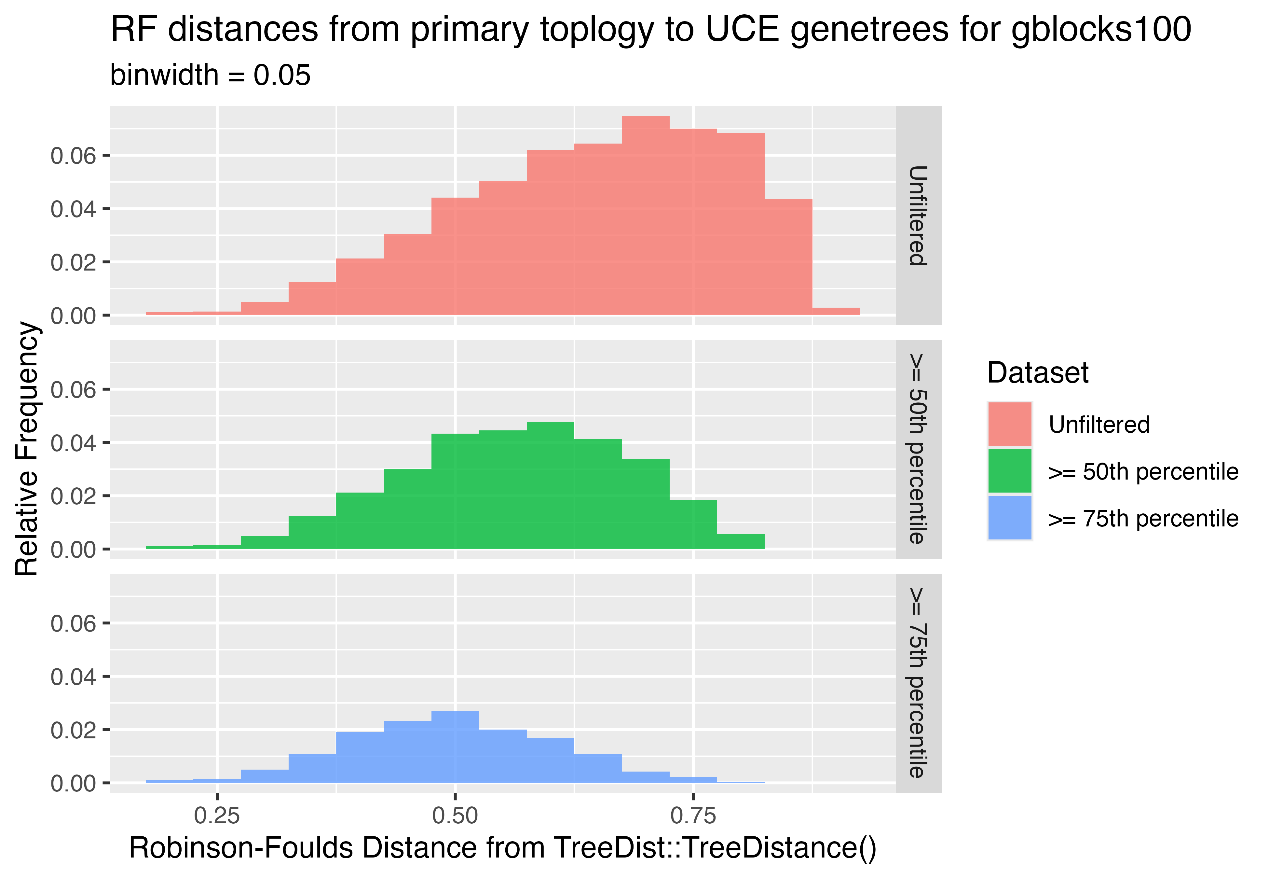

Figure S22: Relative frequencies of Robinson-Foulds distances all loci trees and the primary topology in the gblocks100 dataset for the unfiltered dataset, the dataset including only the top 50% of loci with the most parsimony informative sites (PIS), and the top 25% of loci with the most PIS

**Concordance**

Below are visualizations of the results of running IQTREE’s gCF (gene concordance factors) and sCF (site concordance factors using likelihood) on the defaultTrim75, defaultTrim100, and Gblocks75 datasets.

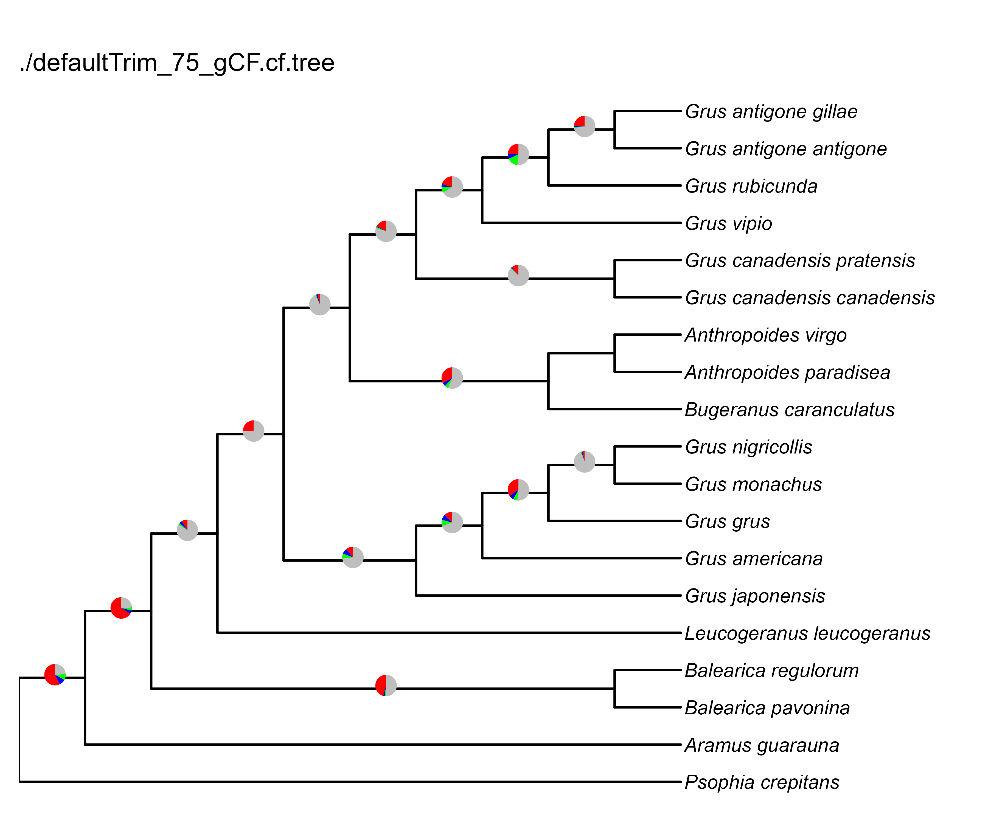

Figure S23: gCF analysis (using IQTREE) for the DefaultTrim75 dataset. Pie charts represent the proportion of gene trees concordant and discordant this topology. Red represents the proportion of concordant gene trees. Blue and green represent the portion discordant with this topology but concordant with the top two nearest neighbor interchange rearrangements at this branch. Grey represents all others all other discordant gene trees that are decisive for this branch.

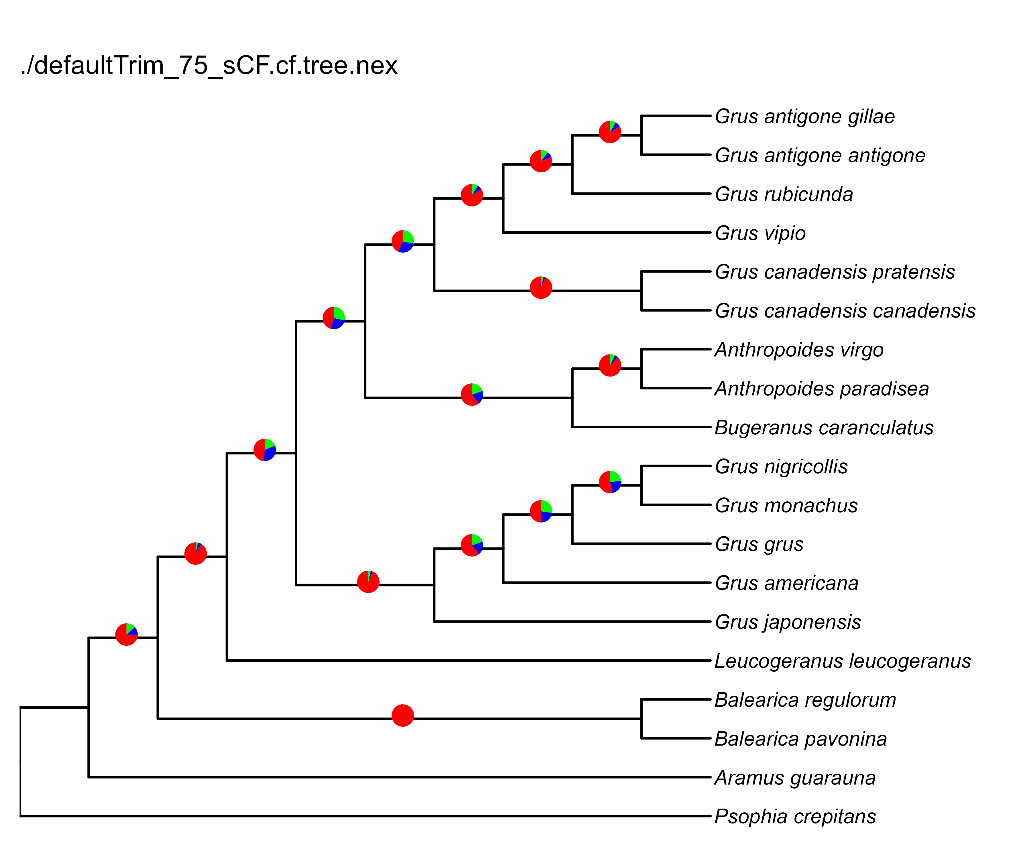

Figure S24: Tree visualizing the sCF analysis (using IQTREE) for the DefaultTrim75 dataset. Pie charts represent the proportion of sites decisive for that branch that were concordant and discordant this topology. Red represents the proportion of concordant gene trees. Blue and green represent the portion discordant with this topology but the one of the two other possible quartet resolutions at that branch.

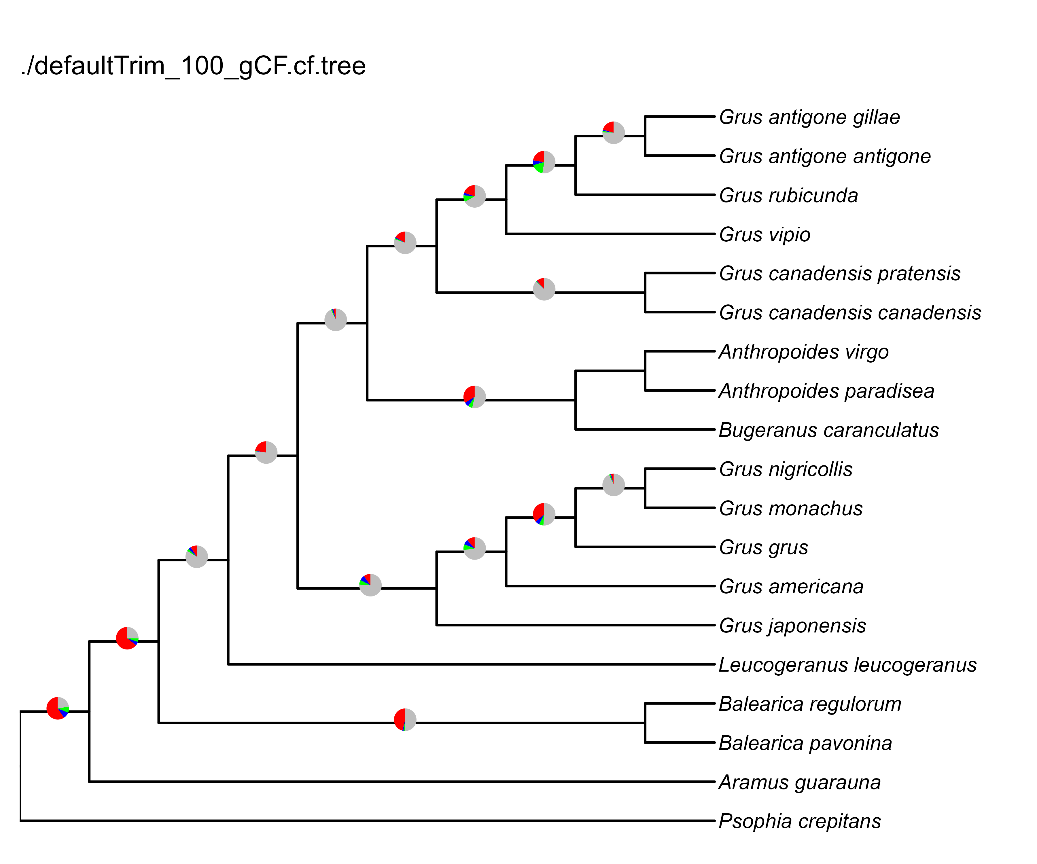

Figure S25: Tree visualizing the gCF analysis (using IQTREE) for the DefaultTrim100 dataset. Pie charts represent the proportion of gene trees concordant and discordant this topology. Red represents the proportion of concordant gene trees. Blue and green represent the portion discordant with this topology but concordant with the top two nearest neighbor interchange rearrangements at this branch. Grey represents all others all other discordant gene trees that are decisive for this branch.

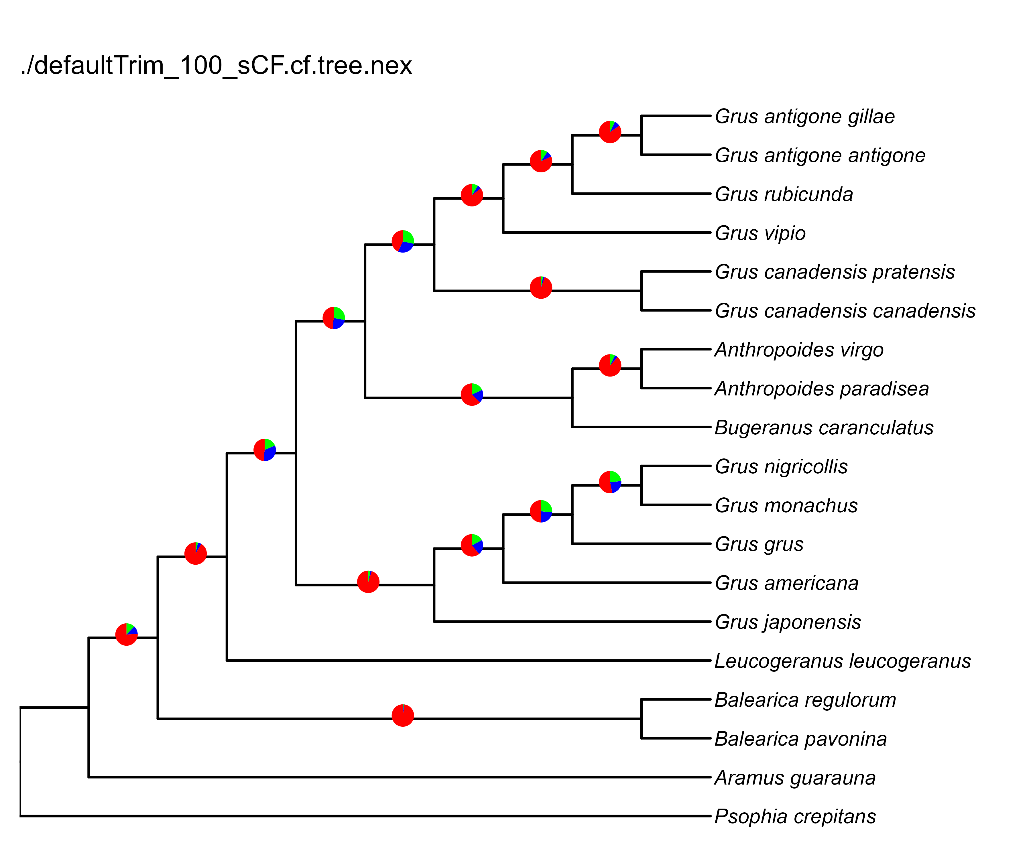

Figure S26: Tree visualizing the sCF analysis (using IQTREE) for the DefaultTrim100 dataset. Pie charts represent the proportion of sites decisive for that branch that were concordant and discordant this topology. Red represents the proportion of concordant gene trees. Blue and green represent the portion discordant with this topology but the one of the two other possible quartet resolutions at that branch.

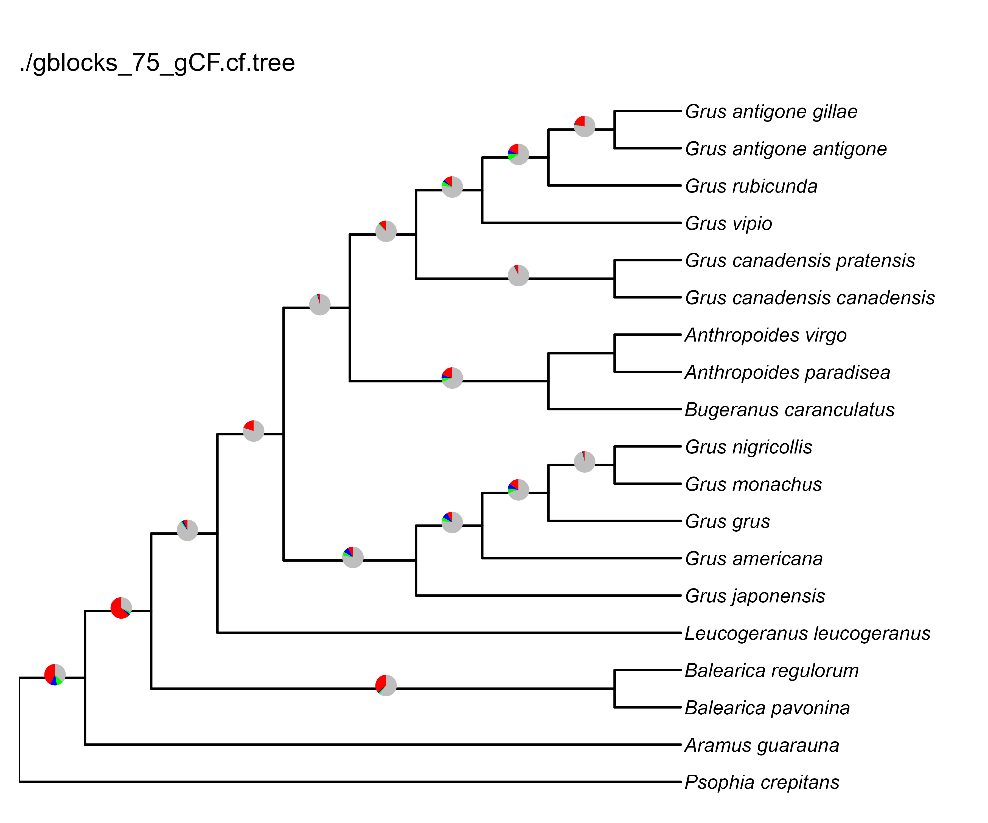

Figure S27: Tree visualizing the gCF analysis (using IQTREE) for the Gblocks75 dataset. Pie charts represent the proportion of gene trees concordant and discordant this topology. Red represents the proportion of concordant gene trees. Blue and green represent the portion discordant with this topology but concordant with the top two nearest neighbor interchange rearrangements at this branch. Grey represents all others all other discordant gene trees that are decisive for this branch.

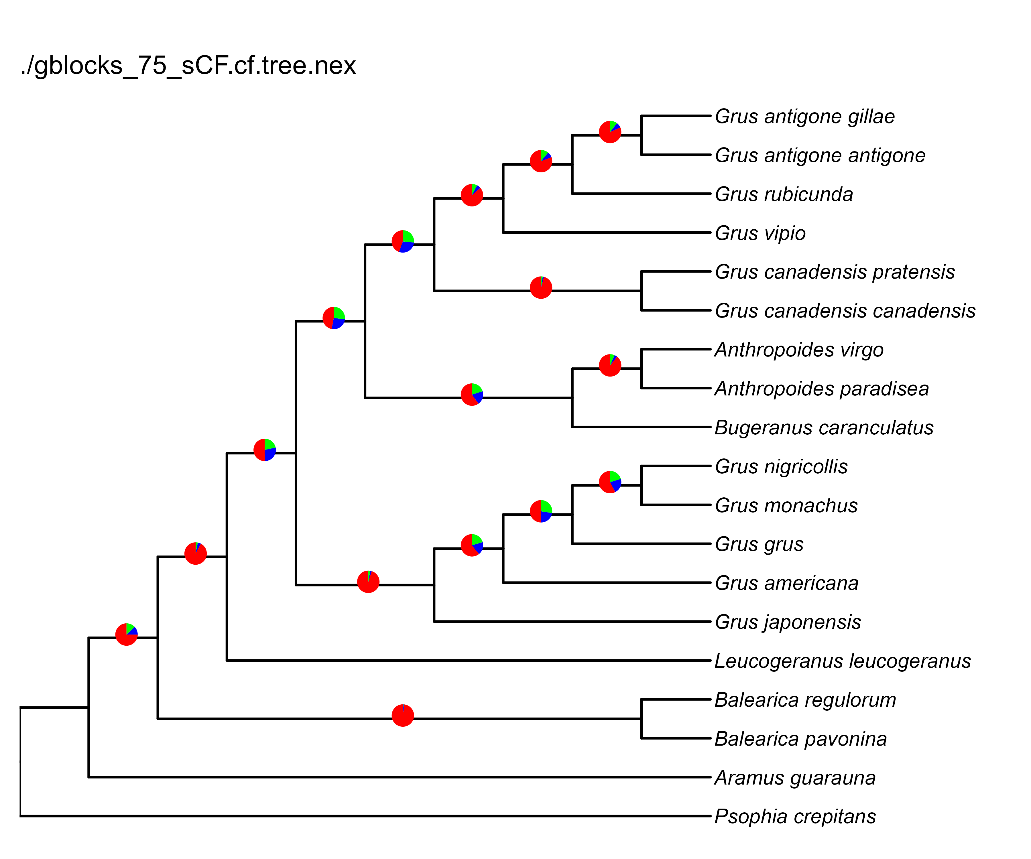

Figure S28: Tree visualizing the sCF analysis (using IQTREE) for the Gblocks75 dataset. Pie charts represent the proportion of sites decisive for that branch that were concordant and discordant this topology. Red represents the proportion of concordant gene trees. Blue and green represent the portion discordant with this topology but the one of the two other possible quartet resolutions at that branch.

**CladeDate fossil calibration**

Table S3: Fossils used in the CladeDate run to create the node age priors for the divergence time estimation. Agess are represented as millions of years before present.

|  | Min_age | Max_age |
| --- | --- | --- |
| Parvigrus pohli (Mayr 2005) | 27.82 | 33.9 |
| Aramus paludigrus (Rasmussen 1997) | 10.9 | 13.7 |
| Balearica exigua (Feduccia and Voorhies 1992) | 10.3 | 13.7 |
| Gruinae sp. (Mayr 2020) | 11.4 | 11.59 |
| Grus pentelici (Gaudry 1862) | 5.33 | 13.82 |
| Grus americana (Emslie 1998) | 1.8 | 2.58 |

Table S4: Parameters for the lognormal priors on node ages used in the BEAST divergence time analysis for each calibrated node.

|  | Offset | Mean (log) | Standard deviation (log) |
| --- | --- | --- | --- |
| Gruoidea Prior | 27.89 | 1.90 | 0.77 |
| Gruidae Prior | 11.41 | 1.05 | 0.97 |

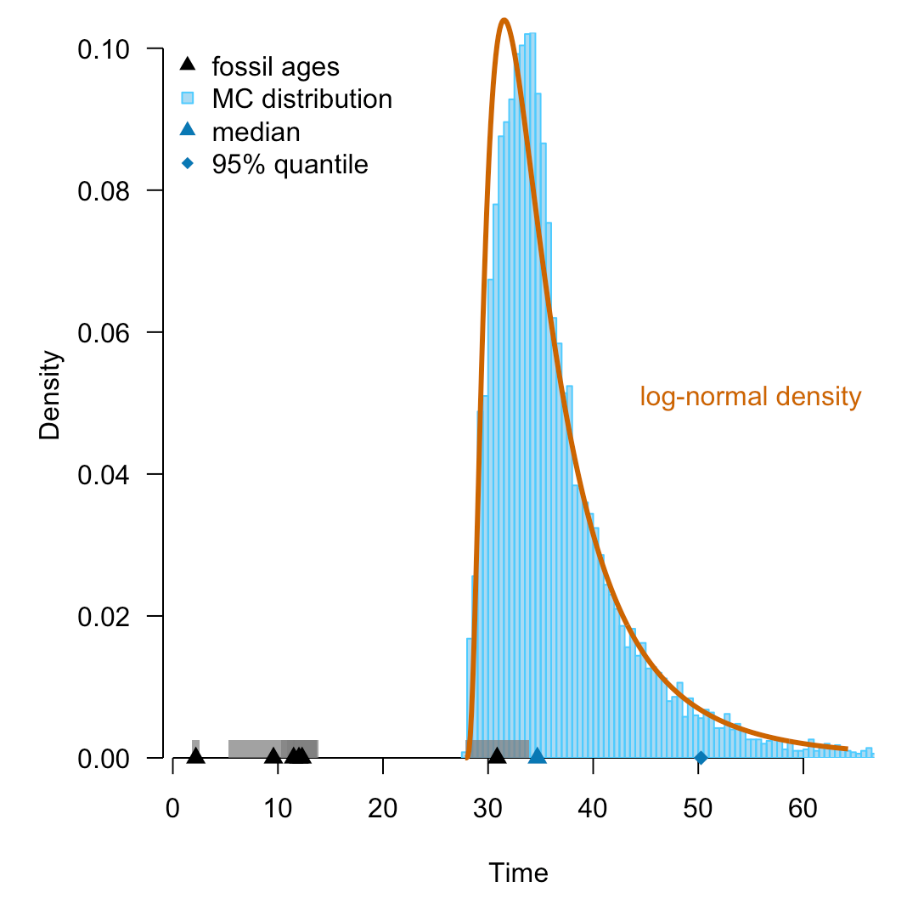

Figure S29: Lognormal prior on node age for the node representing the divergence between the Grey-winged Trumpeter and Gruidae + Aramus (Gruioidea). Black triangles represent the mean ages of fossils used to calibrate this node, while the grey bars surrounding those triangles represent the range between the minimum and maximum ages for that fossil (see Table S3).

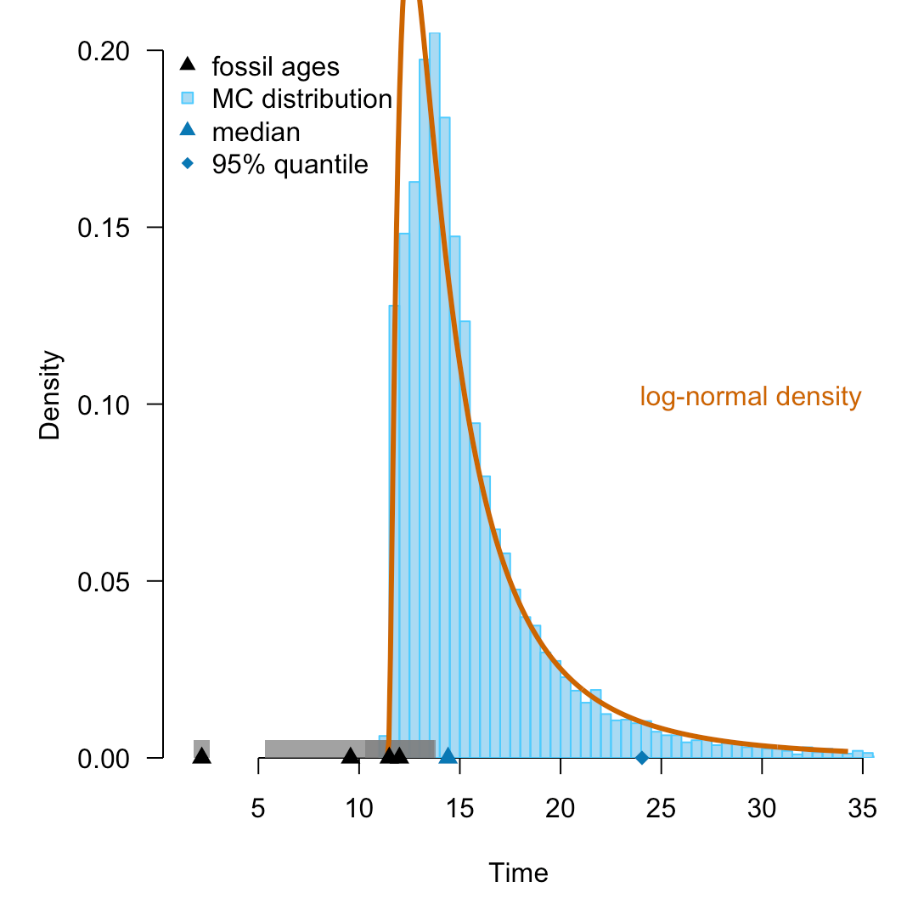

Figure S30: Lognormal prior on node age for the node representing the divergence between Balearicinae, the African crowned-cranes, and Gruinae. Black triangles represent the mean ages of fossils used to calibrate this node, while the grey bars surrounding those triangles represent the range between the minimum and maximum ages for that fossil (see Table S3).

**Historical Biogeography**

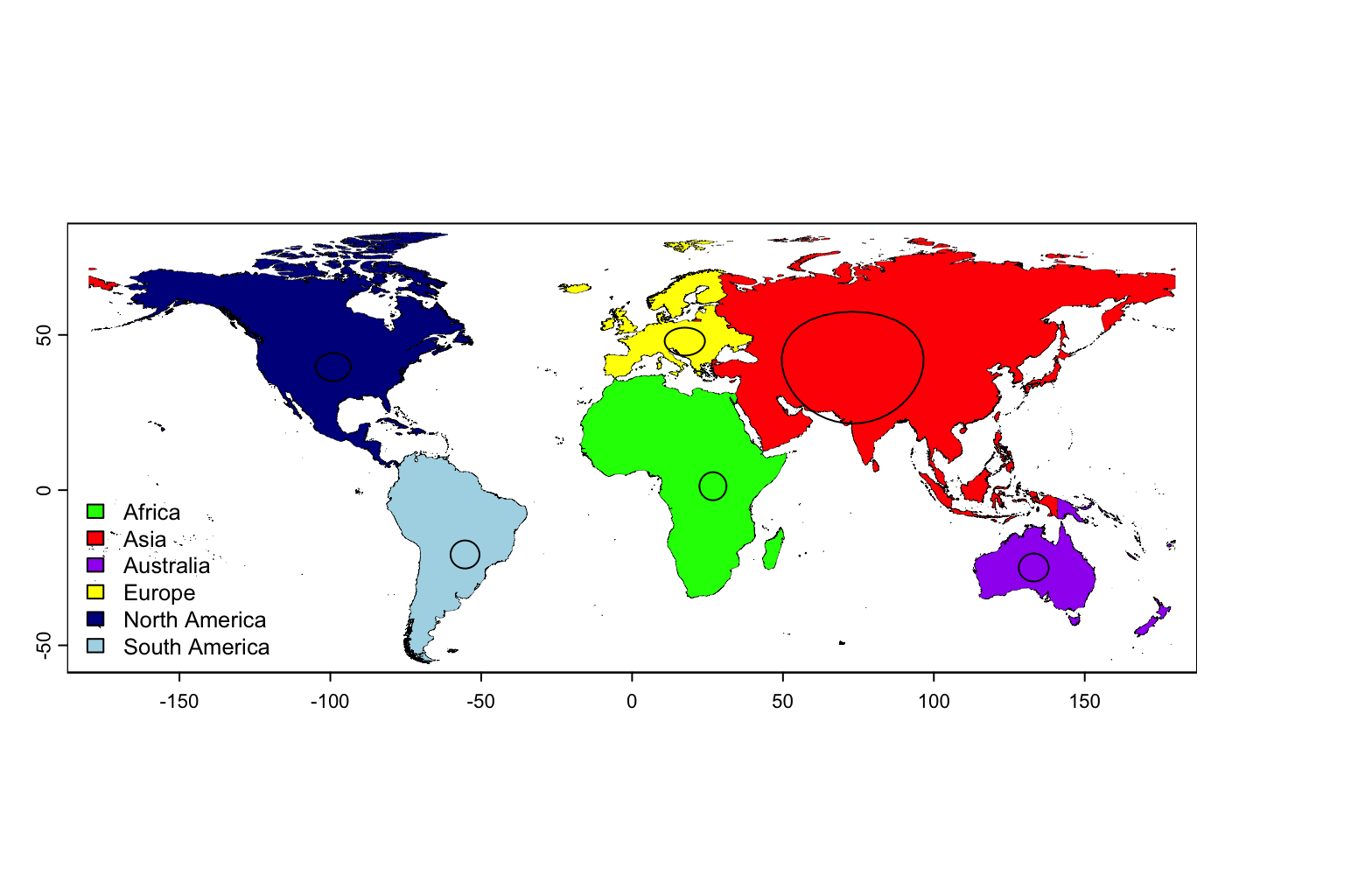

Figure S31: Centroid buffers used for each continent (black circles). The relative distances between continents were estimated by finding the shortest distance between the edges of these circles. For example, the distance between the nearest edges of the Australian and Asan circles divided by the shortest pairwise distance represents the final relative distance between those two continents.

Table S5: Relative distances between continents used in the BioGeoBEARS analysis. N = North America; S = South America; F = Africa; E = Europe; A = Asia; U = Australia.

|  | **N** | **S** | **F** | **E** | **A** | **U** |
| --- | --- | --- | --- | --- | --- | --- |
| **N** | 0 | 3.6 | 6 | 3.8 | 4.4 | 7 |
| **S** | 3.6 | 0 | 4.2 | 4.8 | 6.2 | 7 |
| **F** | 6 | 4.2 | 0 | 2.1 | 1.9 | 5.4 |
| **E** | 3.8 | 4.8 | 2.1 | 0 | 1 | 6.5 |
| **A** | 4.4 | 6.2 | 1.9 | 1 | 0 | 3.5 |
| **U** | 7 | 7 | 5.4 | 6.5 | 3.5 | 0 |

Table S6: Dispersal multipliers between continents used in the BioGeoBEARS analysis. Note that this is a symmetric matrix with the exception of Australia-to-Asia dispersal multiplier being set to near zero while the Asia-to-Australia dispersal multiplier was set to 1. N = North America; S = South America; F = Africa; E = Europe; A = Asia; U = Australia.

|  | **N** | **S** | **F** | **E** | **A** | **U** |
| --- | --- | --- | --- | --- | --- | --- |
| **N** | 1 | 1 | 0.0000001 | 0.0000001 | 1 | 0.0000001 |
| **S** | 1 | 1 | 0.0000001 | 0.0000001 | 0.0000001 | 0.0000001 |
| **F** | 0.0000001 | 0.0000001 | 1 | 1 | 1 | 0.0000001 |
| **E** | 0.0000001 | 0.0000001 | 1 | 1 | 1 | 0.0000001 |
| **A** | 1 | 0.0000001 | 1 | 1 | 1 | 1 |
| **U** | 0.0000001 | 0.0000001 | 0.0000001 | 0.0000001 | 0.0000001 | 1 |

Table S7: Results of the BioGeoBEARS analysis for all tested model. LnL = ln(likelihood); Parameters = Parameter count; d = dispersal parameter in BioGeoBEARS supermodel; e = extinction parameter in BioGeoBEARS supermodel; j = jump parameter in BioGeoBEARS supermodel; AICc = Akaike information criterion corrected for sample size.

|  | LnL | Parameters | d | e | j | AICc |
| --- | --- | --- | --- | --- | --- | --- |
| DEC | -39.79 | 2 | 0.015 | 1.00E-12 | NA | 84.33 |
| DEC+J | -35.28 | 3 | 0.0075 | 1.00E-12 | 0.11 | 78.16 |
| DIVALIKE | -43.01 | 2 | 0.022 | 1.00E-12 | NA | 90.77 |
| DIVALIKE+J | -36.01 | 3 | 0.0089 | 1.00E-12 | 0.11 | 79.62 |
| BAYAREALIKE | -51.78 | 2 | 0.029 | 0.06 | NA | 108.3 |
| BAYAREALIKE+J | -38.63 | 3 | 0.0061 | 0.0035 | 0.15 | 84.86 |

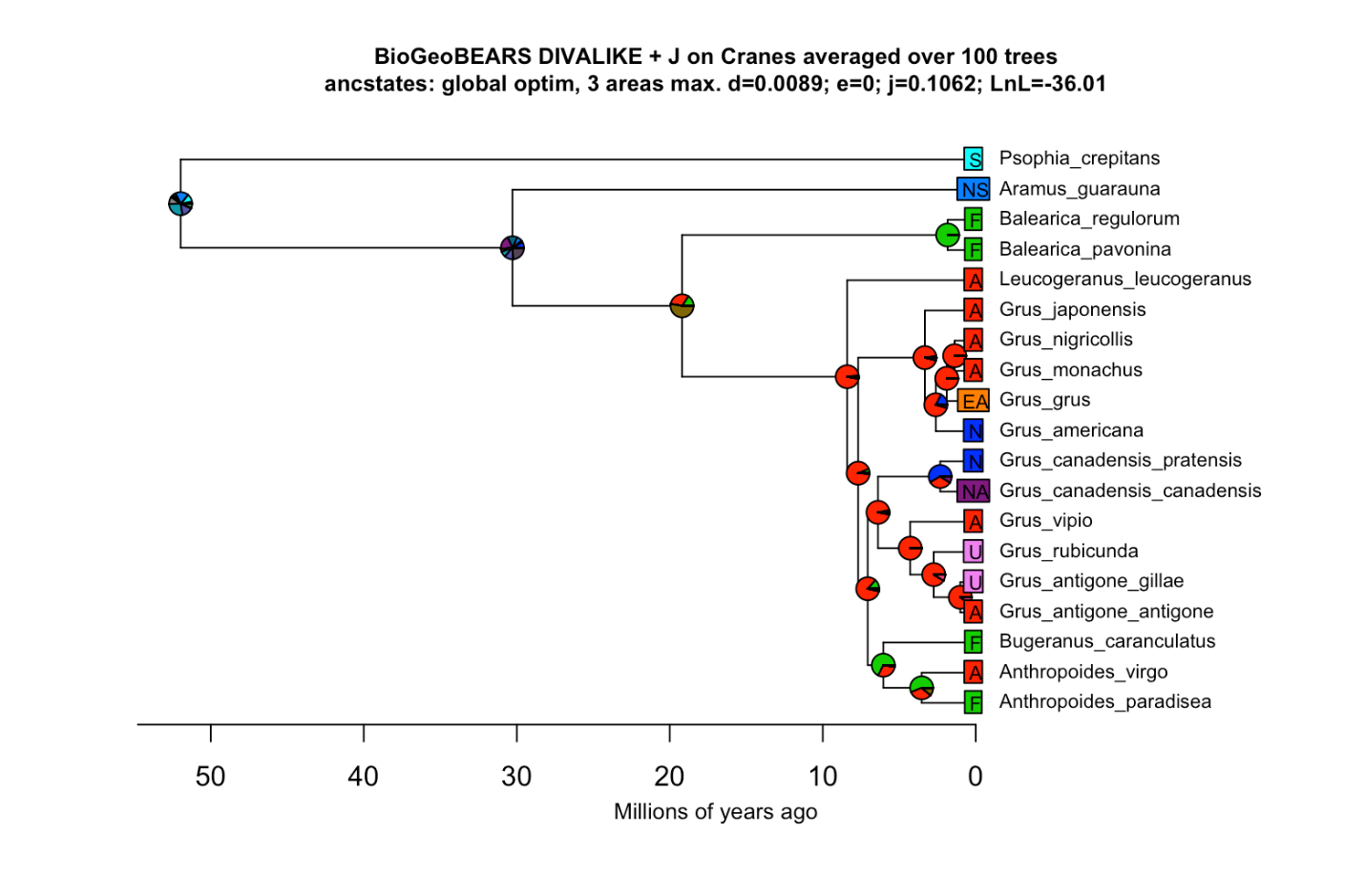

Figure S32: Biogeographic history of cranes under BioGeoBEARS DIVALIKE+j model. This figure includes the two outgroups. Pie charts represent the relative probabilities that the preceding branch occupied different areas or combinations thereof. Red = Asia; Green = Africa; Dark Blue = North America; Mauve = Australia; Orange = Europe and Asia; Dark Purple = North America and Asia; Brown = Africa and Asia.

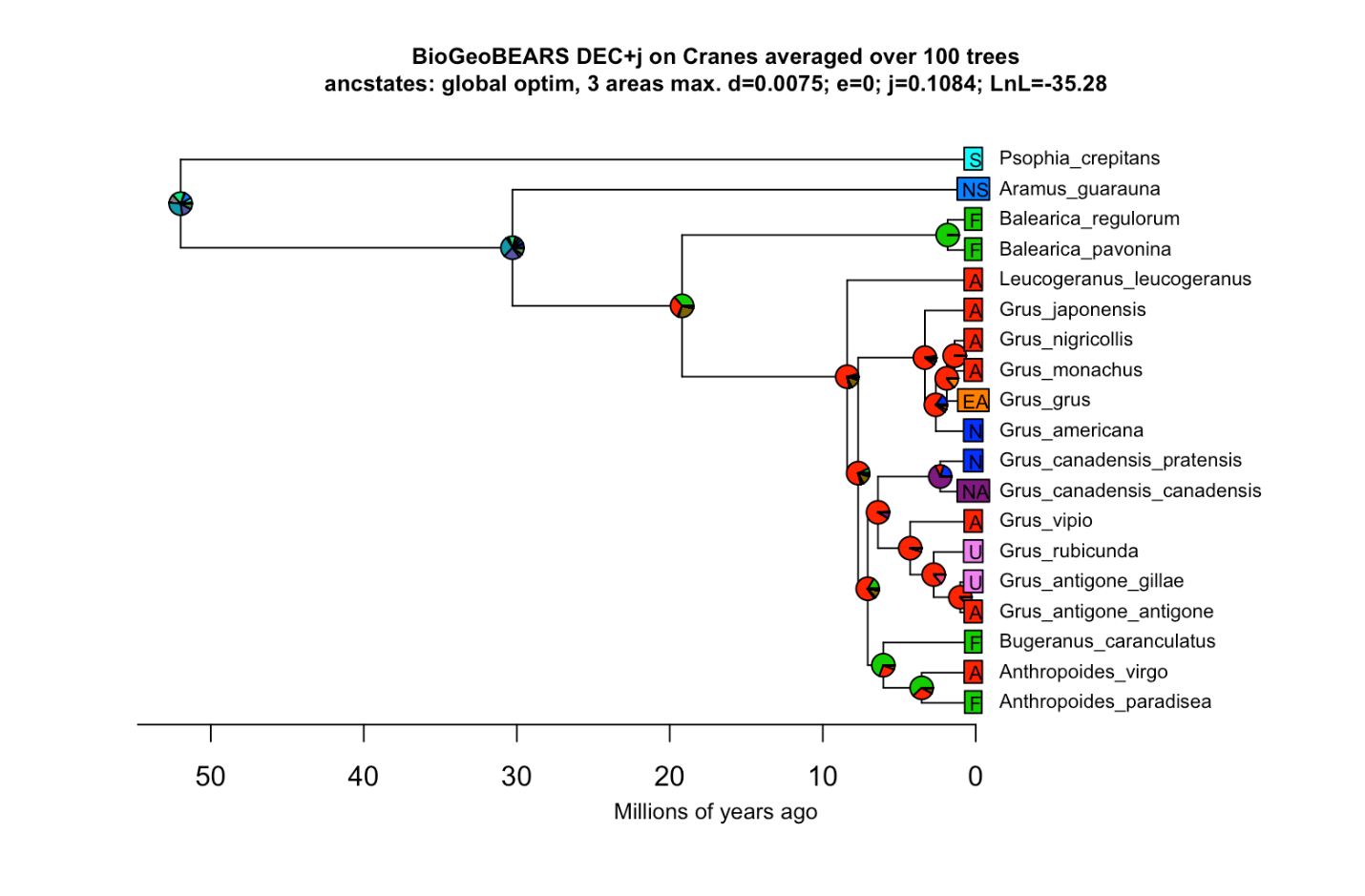

Figure S33: Biogeographic history of cranes under BioGeoBEARS DECE+j model. This figure includes the two outgroups. Pie charts represent the relative probabilities that the preceding branch occupied different areas or combinations thereof. Red = Asia; Green = Africa; Dark Blue = North America; Mauve = Australia; Orange = Europe and Asia; Dark Purple = North America and Asia; Brown = Africa and Asia.

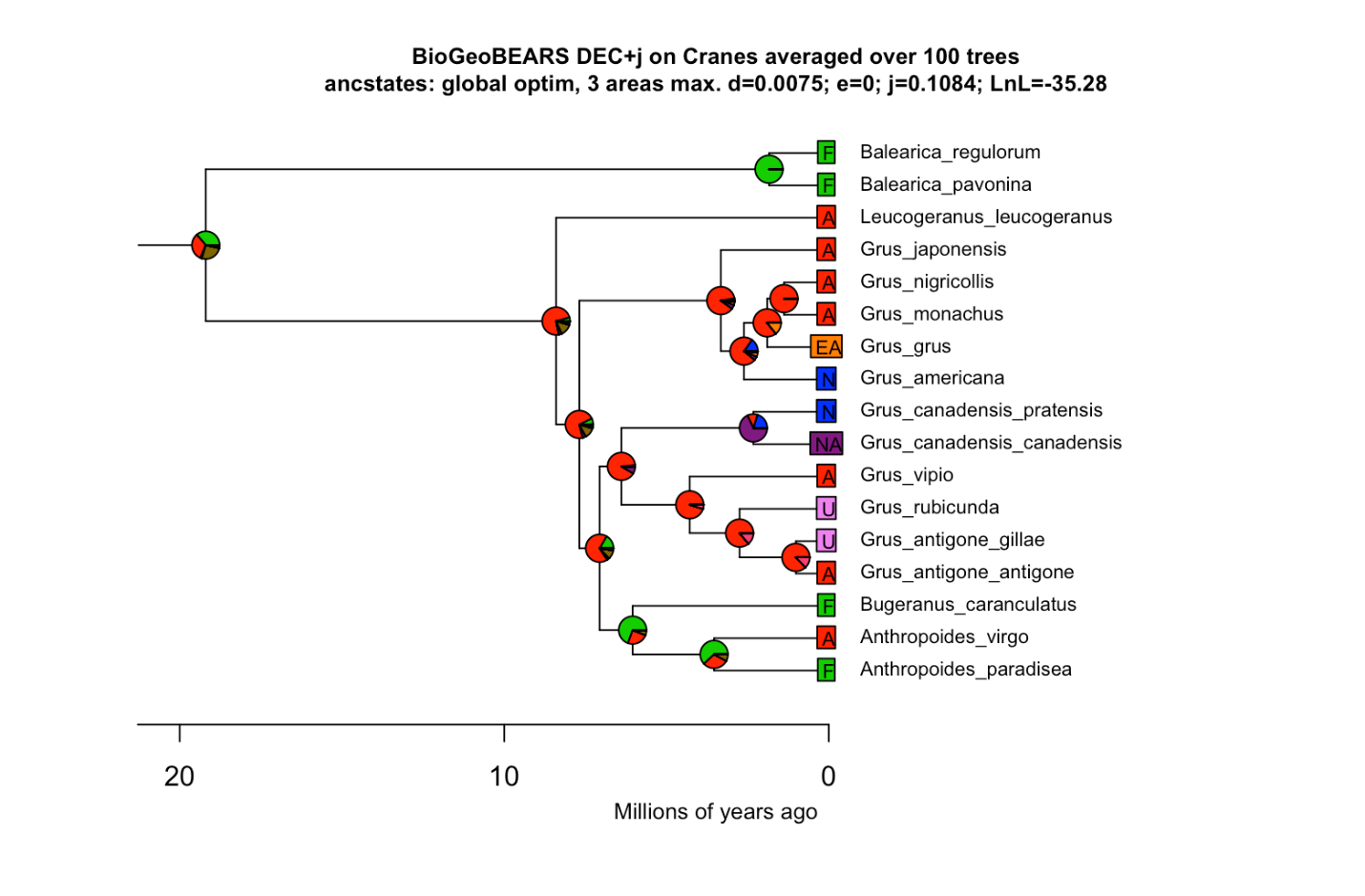

Figure S34: Biogeographic history of cranes under BioGeoBEARS DECE+j model. Pie charts represent the relative probabilities that the preceding branch occupied different areas or combinations thereof. Red = Asia; Green = Africa; Dark Blue = North America; Mauve = Australia; Orange = Europe and Asia; Dark Purple = North America and Asia; Brown = Africa and Asia.

**Code for creating distance matrix used in BioGeoBEARS analysis**

```
# Get distances between continent midpoints and normalize (shortest distance = 1) as proxy for distance matrix
library(dplyr)
library(tidyterra)
library(geodata)

all_countries <- world(resolution = 3, level = 0, path = "world_country_shapefiles")
country_codes <- country_codes()
all_countries <- all_countries %>% left_join(country_codes, by = join_by("GID_0" == "ISO3"))

# move Russia to Asia...
all_countries <- all_countries %>% mutate(continent = if_else(NAME_0 == "Russia", "Asia", continent))

# Drop Antarctica
all_countries <- all_countries %>% filter(continent != "Antarctica")

# Remove Greenland as this will affect the "center" of NA
all_countries <- all_countries %>% filter(NAME_0 != "Greenland")

# change "Oceania" to "Australia" for consistency with model
all_countries <- all_countries %>% mutate(continent = if_else(continent == "Oceania", "Australia", continent))

# aggregate continents (don't need countries for this)
all_continents <- aggregate(all_countries, by = "continent")
rm(all_countries)

# plot the map for vis (presentation)
plot(all_continents, "continent", lwd = 0.2, plg = list(x = "bottomleft"), col = c("green", "red", "purple", "yellow", "darkblue", "lightblue"))

# Get centroids
all_continents_centroids <- centroids(all_continents, inside = TRUE)

# apply buffers (Asia = 2000km buffer, all others = 500 km buffer)
all_continents_centroids_noAsia <- all_continents_centroids %>% filter(continent != "Asia")
all_continents_centroids_noAsia <- buffer(all_continents_centroids_noAsia, width = 500*1000)
all_continents_centroids_Asia <- all_continents_centroids %>% filter(continent == "Asia")
all_continents_centroids_Asia <- buffer(all_continents_centroids_Asia, width = 2000*1000)

# combine centroids
all_centroids <- rbind(all_continents_centroids_noAsia, all_continents_centroids_Asia)

# plot with centroids
plot(all_continents, "continent", lwd = 0.2, plg = list(x = "bottomleft"), col = c("green", "red", "purple", "yellow", "darkblue", "lightblue"))
polys(all_centroids)

# Distances between centroids and conversion to matrix
all_continents_centroids_dist <- distance(all_centroids %>% select(continent), unit = "km", method = "geo")
all_continents_centroids_dist_mat <- as.matrix(all_continents_centroids_dist)
rownames(all_continents_centroids_dist_mat) <- all_centroids$continent
colnames(all_continents_centroids_dist_mat) <- all_centroids$continent

# normalize to smallest distance = 1 and round to 1 decimal place
all_continents_centroids_dist_mat_final <- round(all_continents_centroids_dist_mat / min(all_continents_centroids_dist_mat[all_continents_centroids_dist_mat > 0]), 1)

# Re-order and rename to match geography file
name_order <- c("North America", "South America", "Africa", "Europe", "Asia", "Australia")
all_continents_centroids_dist_mat_final <- all_continents_centroids_dist_mat_final[name_order,name_order]
new_names <- c("N", "S", "F", "E", "A", "U")
rownames(all_continents_centroids_dist_mat_final) <- new_names
colnames(all_continents_centroids_dist_mat_final) <- new_names
all_continents_centroids_dist_mat_final

# Write to file
write.table(all_continents_centroids_dist_mat_final, file = "cranes_distanceFile_raw.txt", sep = "\t", row.names = FALSE)
```
